# Intermolecular FRET imaging using mean photon nanotimes in PIE-FLIM

**DOI:** 10.64898/2026.12.25.776756

**Authors:** Debjit Roy, Ariel Hadad, Eitan Lerner

## Abstract

**Motivation:** Unlike in intramolecular constructs, intermolecular Förster resonance energy transfer (FRET) imaging does not guarantee a defined donor-to-acceptor molar ratio or acceptor occupancy at every donor site. Consequently, the local donor:acceptor molar ratio can vary across an image, and an individual pixel may contain both FRET-engaged and non-FRET donor subpopulations. The measured donor mean fluorescence lifetime is influenced by the apparent FRET efficiency, and the relative fluorescence contributions of FRET-engaged and non-FRET donors. Because FRET quenches the donor fluorescence, non-FRET donors contribute nonlinearly to this mean and can obscure efficient transfer within a smaller donor subpopulation. Additionally, since means of photon detection times are simpler and faster to calculate than fluorescence lifetime component analyses, introducing a theoretical framework for using them in FRET analyses is preferable. We developed a FRET imaging framework using mean photon nanotimes from all detection channels in a pulsed-interleaved excitation (PIE) fluorescence lifetime imaging microscopy (FLIM) experiment.

**Summary:** Intermolecular Förster resonance energy transfer (FRET) imaging is useful for studying the localization of biomolecules interacting within 10 nm proximities. However, it is oftentimes difficult to employ owing to contributions from non-FRET molecular fractions. Solving this requires using fluorescence lifetime imaging microscopy together with elaborate component analyses, some of which rely on model-fitting pixel photon data across multiple image pixels. Here, we introduce a fit-free, pulsed-interleaved excitation fluorescence lifetime imaging microscopy framework to resolve apparent FRET efficiency images and the underlying FRET-engaged and non-FRET fractions. Applying this theoretical framework to SH-SY5Y cells tagging F-actin and non-muscle myosin IIA resolve actin-localized FRET against an elevated background of non-FRET contributions. Overall, this approach can be used to study intermolecular proximities and interactions in many scenarios using FRET and relying on the swift calculation of pixel-wise mean photon nanotimes from all experimental readouts.

**GRAPHICAL ABSTRACT:** 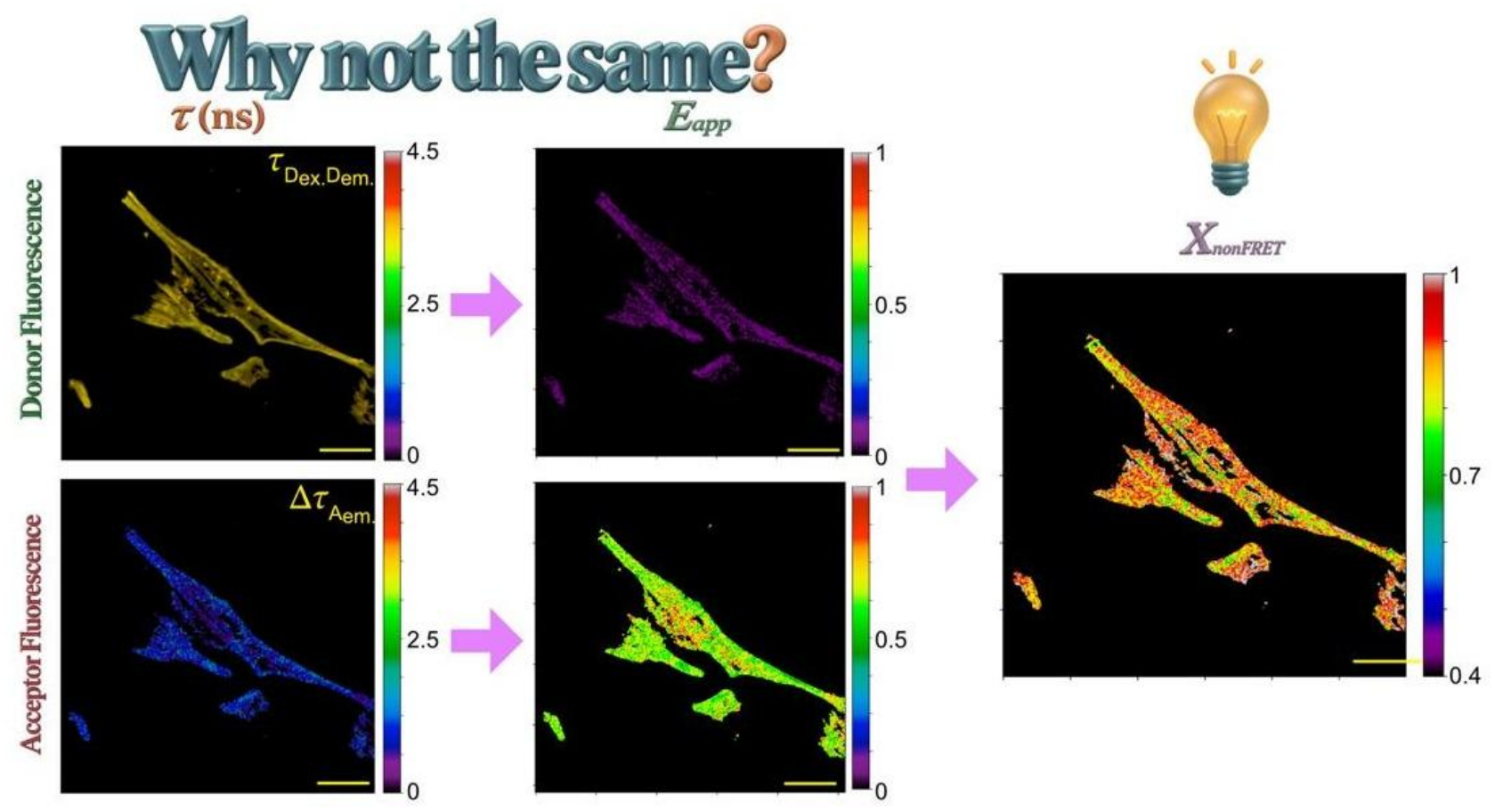

## INTRODUCTION

Förster resonance energy transfer (FRET) imaging is a fluorescence microscopy technique that utilizes the non-radiative transfer of excitation energy from an excited donor (*D*) fluorophore to a nearby ground-state acceptor (*A*) fluorophore through weak dipole-dipole coulombic interactions^1–3^. A key strength of FRET imaging lies in its sensitivity to *D*-*A* proximity over distances typically <10 nm, well below the optical diffraction limit at the visible range. This sensitivity to molecular proximity enables the investigation of transient biomolecular interactions and nanoscale structural rearrangements in living systems, providing molecular-level insights beyond those accessible through conventional fluorescence colocalization microscopy^4–7^.

FRET between an excited *D*-tagged molecule and a nearby *A*-tagged molecule produces two complementary photophysical signatures: (i) quenched *D* fluorescence, with reduced fluorescence intensity and lifetime, and (ii) FRET-sensitized *A* fluorescence, characterized by enhanced *A* fluorescence intensity and lifetime. Quantitative FRET imaging relies almost exclusively on the *D* fluorescence detection, tracking fluorescence lifetime reduction via fluorescence lifetime imaging microscopy (FLIM)-FRET.

For intermolecular FRET imaging, target molecules are typically labeled independently with *D* and *A* fluorophores via genetically encoded fluorescent proteins (FPs), self-labeling tags, chemical conjugation, immunofluorescence, or other affinity-based probes. Unlike intramolecular constructs with fixed covalent stoichiometry, intermolecular systems do not guarantee a defined *D:A* molar ratio or *A* occupancy at every *D* site. Across these fluorescent tagging strategies, variations in expression and degradation levels, local concentrations, binding equilibria, labeling efficiencies, fluorophore maturation, photophysical activity, and photobleaching routinely produce coexisting FRET-engaged and non-FRET *D* populations. Even physically associated partners may fail to undergo appreciable FRET if their *D*-*A* proximity is larger than what supports FRET, or in certain dipole-dipole orientations. Thus, within a single image pixel, only a subset of *D*-tagged molecules may be in close proximity to *A*-tagged molecules sufficiently to support FRET. For example, in intermolecular interaction studies such as receptor tyrosine kinase clustering^8^, GPCR activation^9^, synaptic vesicle recycling^10^, focal adhesions^11^, transcriptional activation^12^, and transcript processing^13^, a single pixel often contains both: (i) FRET-engaged *D*- and *A*-tagged molecules contributing FRET-modulated fluorescence, and (ii) excess unbound/non-interacting *D*-tagged molecules contributing unquenched fluorescence. The changes in the *D* mean fluorescence lifetime can therefore arise from (i) weakly interacting *D*-*A* tagged molecule pairs with lower FRET efficiencies among many non-interacting *D*-tagged molecules, (ii) strongly interacting *D*-*A* tagged molecule pairs with high FRET efficiencies in a smaller subset of non-interacting *D*-tagged molecules, or (iii) a combination of both. Uncoupled/non-interacting *D*-tagged molecules bias the experimentally acquired *D* mean fluorescence lifetime, which renders it difficult to accurately determine the underlying mean FRET efficiency without an independent measure of the non-FRET *D* fraction. Extracting the non-FRET *D* fraction decoupled from the FRET efficiencies of the FRET-engaged fraction is possible through analyses of *D* fluorescence lifetime components, either through pixel-wise model fitting^14–21^, or via phasor transformation^22–30^. Simple utilization of *D* mean fluorescence lifetimes cannot solely resolve this without using fluorescence component analyses. Distinguishing these possibilities requires a defined analytical approach that selectively reports the fraction of *D*-tagged molecules engaged in FRET.

FRET-sensitized *A* fluorescence is seldomly utilized as an independent readout of mean FRET efficiency in quantitative FRET imaging. In intensity-based FRET imaging, FRET-sensitized *A* fluorescence is confounded by *D* spectral crosstalk, arising from both (i) *D* fluorescence spectrally leaking into the *A* fluorescence detection channel (*Lk*), and (ii) direct excitation of the *A* at the wavelength intended for *D* excitation (*Dir*). Furthermore, uncontrolled spatial variations in *D*:*A*-tagged molecular stoichiometry obscure genuine FRET from local accumulation of *A*-tagged molecules. These ambiguities become especially problematic when FRET-engaged and non-FRET fractions coexist in a heterogeneous cellular sample.

As for FLIM-FRET approaches using the information from FRET-sensitized *A* mean fluorescence lifetimes, previous work demonstrated the advantages of analyzing the rise component of FRET-sensitized *A* fluorescence decay to disentangle the fluorescence contributions of FRET-engaged and non-FRET *D*s via model-fitting^4,31,32^ or phasor analyses^33^. Mean *A* photon detection times have been utilized in single-molecule measurements as well. However, extracting quantitative image contrast for FRET imaging using the mean photon nanotime, *i*.*e*., the algebraic mean of photon detection times relative to the moment of excitation) of *A* fluorescence in FLIM-FRET remains largely unexplored. Here, we use pulsed-interleaved excitation FLIM (PIE-FLIM)^34–36^, to turn FRET-sensitized *A* fluorescence into a quantitative FRET image contrast without requiring analyses of fluorescence lifetime components. We do so by calculating the mean photon nanotime per pixel, representing the intensity-weighted mean fluorescence lifetimes, across three photon detection streams: (i) *D* fluorescence following *D* excitation, referred to as *D*_*ex*._*D*_*em*._, (ii) FRET-sensitized *A* fluorescence following *D* excitation, referred to as *D*_*ex*._*A*_*em*._, and (iii) *A* fluorescence following direct *A* excitation, referred to as *A*_*ex*._*A*_*em*._. The difference between the two types of *A* mean photon nanotimes^36–39^ (ii) and (iii) yields the mean delay associated with FRET. Combining this observable with the experimental *D* mean photon nanotime^36,40–44^ and a matching *D*-only reference yields images of apparent FRET efficiencies, *E*_*App*_, and the molar fraction of non-FRET *D*-tagged molecules, *x*_*nonFRET*_, under the assumption of two subpopulations, one engaged in FRET, and another not. We demonstrate this approach in SH-SY5Y cells fluorescently tagged for F-actin and non-muscle myosin IIA. For the sake of simplicity, the following discussion focuses on FRET imaging, although the theoretical considerations presented in this work extend directly to other PIE-based FRET measurements, whether they be single-molecule or single-cell photon bursts.

## RESULTS

### Theoretical Framework

It is desirable to quantitatively report the mean FRET efficiency, *E*, per unit (*e*.*g*., pixel). This metric provides a physically meaningful measure of *D*-*A* proximities, as well as other photophysical parameters that influence the FRET process^1–3^. Accordingly, in FRET imaging, the parameters used in generating the FRET image contrast must relate directly to *E*.

Intensity-based FRET represents one of the most widely employed approaches, owing to its experimental simplicity, acquisition speed and compatibility with conventional fluorescence microscopy platforms. The popular approach is to report the ratio of *A* and *D* fluorescence intensities following *D* excitation^45^, which is known as the FRET ratio^46^. The reciprocal changes in *D* and *A* fluorescence intensities influenced by energy transfer render the FRET ratio particularly sensitive to changes in *E* and in the fraction of *D*- coupled to *A*-tagged molecules through FRET. Under ideal conditions where the molar ratio of fluorescently-active *D*s and *A*s is unity, such as in intramolecular FRET, the FRET ratio reflects *E* alongside the fluorophore fluorescence quantum yields (*QY*s) of *D* and *A* and their fluorescence detection efficiencies, but remains susceptible to spectral crosstalk (*i*.*e*., *Lk, Dir*). *D* and *A* fluorescence intensities also depend on their corresponding local concentrations in the imaged sample. Consequently, spatial variations in *D*:*A* stoichiometry, differential fluorophore maturation, labeling efficiencies and photobleaching may introduce substantial heterogeneities in FRET ratio images. One of the fundamental limitations of intensity-based FRET imaging arises from the coexistence of FRET-engaged and non-FRET *D*-tagged molecules within individual image pixels. These complexities lead to practical imperfections, which restrict determining the fraction of the non-FRET *D*-tagged molecules and *E* independently from intensity-based FRET ratios alone, making it unreliable as a quantitative image contrast.

Challenges in calibrating intensity-based FRET measurements motivated the adoption of FLIM-FRET, which utilizes the influence of FRET on the excited-state depopulation kinetics of *D* and *A*. Time-resolved fluorescence measurements provide an additional dimension of molecular contrast with reduced dependence on excitation intensity, fluorophore concentration, and detection efficiency.

With this advantage, there are several approaches to account for FRET using fluorescence lifetime parameters. While some approaches resolve *D* fluorescence decays into separate fluorescence lifetime components, simpler treatments rely on the mean fluorescence lifetimes^47,48^.

In FLIM-FRET, a popular approach uses the mean fluorescence lifetimes of *D*-tagged molecules in presence of FRET-active *A*-tagged molecules, 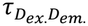, as image contrast for FRET. 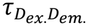 measures how quickly the *D* excited-state depopulates. Since FRET introduces an additional nonradiative decay pathway, a FRET-engaged *D* spends less time in its excited state before depopulating. The *E* value of FRET between *D* and *A* can be calculated through *D* fluorescence, since it depends on the reduction of 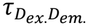 in the presence of FRET, 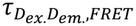, relative to the mean fluorescence lifetime of *D* in its absence, 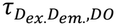 (eq. 1).

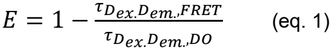

The *D* mean fluorescence lifetime approach (eq. 1) relies on the assumptions that (i) the experimentally acquired 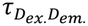 equals the underlying 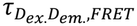 of the FRET-engaged *D*-tagged molecules, and that (ii) 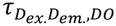 is either constant or known a priory. The reference lifetime 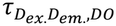 can be obtained from the (i) literature, (ii) matching *D*-only sample, (iii) long lifetime component of *D* fluorescence decays fitted to a sum-of-exponentials, (iv) same sample after sufficiently complete and selective *A* photobleaching, provided bleaching preserves *D* photophysics, or (v) *D* mean fluorescence lifetimes in pixels having no corresponding *A* detected photons^7,49,50^.

In fact, when FRET-engaged and non-FRET *D*-tagged molecules coexist within a pixel, the experimentally acquired 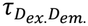 reflects both subpopulations, in proportion to their fraction of detected *D* photons. In such a mixed/heterogeneous scenario the experimentally acquired 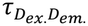 is not equal to 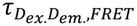, which represents only the FRET-engaged subpopulation. Since non-FRET *D*-tagged molecules contribute to the measured *D* fluorescence decay, a single mean *D* fluorescence lifetime may conflate changes in the fraction of FRET-engaged *D*-tagged molecules with changes in their *E* values. In such a situation, knowing 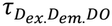, the fraction of the non-FRET subpopulation, and its contribution to the fluorescence signal in a pixel are required for transforming experimentally acquired 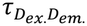 data into *E* values per pixel. If *f*_*nonFRET*_ denotes the fraction of detected *D* photons originating from non-FRET *D*-tagged molecules, experimentally acquired 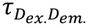 can be represented as a weighted average of FRET-engaged and non-FRET contributions (eq. 2).

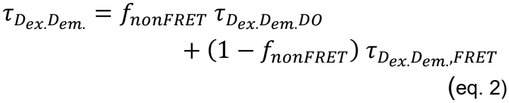

If a calibration construct with a known *E* value is available, 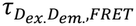 can be determined (using eq. 1), and the experimentally acquired 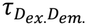 can then be used to estimate the fractions of the FRET-engaged and non-FRET *D*-tagged molecules (using eq. 2)^48,51^.

### Acceptor mean fluorescence lifetime-based FRET imaging

*D*-channel measurements omit the complementary kinetic information encoded in FRET-sensitized *A* fluorescence. Here we show that 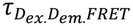, estimated from FRET-sensitized *A* fluorescence, provides an independent *A*-based contrast for FRET imaging.

By interleaving a direct *A*-excitation pulse alongside *D* excitation at nanosecond timescales, PIE decouples FRET-sensitized *A* fluorescence from directly excited *A* fluorescence and allows both to be recorded synchronously. Specifically, this approach records three distinct time-resolved signals for every recorded unit (*e*.*g*., pixel): (i) *D*_*ex*._*D*_*em*._, (ii) *D*_*ex*._*A*_*em*._, and (iii), *A*_*ex*._*A*_*em*._. Combining these detection channels within a single acquisition enables the estimation of *E*.

Because *A*_*ex*._*A*_*em*._ probes the fluorescently active *A* population independently of FRET, it allows pixel-wise FRET imaging to reliably distinguish genuine low-FRET pairs from a *D*-only subpopulation of molecules or from complexes with fluorescently inactive *A*s. Furthermore, PIE supports in situ calibration of FRET-sensitized *A* fluorescence, directly correcting *Dir* and *Lk*.

FRET-sensitized *A* fluorescence arises from sequential excitation energy transfer and fluorescence decay kinetics: (i) energy is transferred from excited *D* to the *A*, followed by (ii) residence in *A’s* fluorescence decay kinetics. Accordingly, its temporal profile can be described by the convolution of FRET-engaged *D*’s decay with *A’*s fluorescence decay following energy transfer. Because the mean of a convolved distribution equals the sum of the means of its components, the *A* mean photon nanotime following *D* excitation is the sum of their corresponding *D* and *A* mean photon nanotimes via direct excitation^37,52^ (eq. 3; see Supplemental Appendix 1). For a single FRET-engaged subpopulation, the FRET-associated fluorescence lifetime delay, 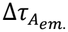, equals the excited-state lifetime of the FRET-engaged *D*-tagged molecules, 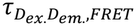, (eq. 3).

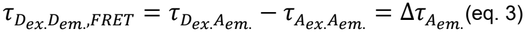

Eq. 3 holds true for a homogeneous population of *D*-tagged molecules engaged in FRET, under conditions of negligible *Lk* and *Dir*, provided that the mean photon nanotime of all directly excited *A*-tagged molecules in the pixel, including non-FRET *A*-tagged molecules, and FRET-sensitized *A*-tagged molecules are the same. Using eqs. 1 and 3, we can calculate the apparent FRET efficiency, *E*_*app*._ (eq. 4).

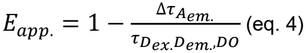

Across FRET-positive controls that share the same 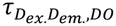, higher *E* values and faster energy transfer shortens this waiting time, 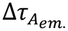. Thus, eq. 4 estimates the mean FRET efficiency of the FRET-engaged subpopulation.

In the case of a mixed population of *Ds*, only the FRET-engaged subpopulation contributes towards the additional delay introduced by energy transfer. Thus, substituting 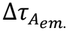 for 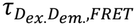 in the *D* mixture equation (eq. 2) yields eq. 5.

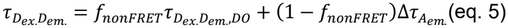

Rearranging this expression yields *f*_*nonFRET*_ (eq. 6).

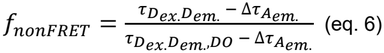

Since FRET reduces the *D* fluorescence QY, a non-FRET *D*-tagged molecule can contribute more detected *D* photons per excitation than a FRET-engaged *D*. Thus *f*_*nonFRET*_ (eq. 6) reports the contribution of non-FRET *D*-tagged molecules relative to the total *D* fluorescence signal, rather than the molar fraction of non-FRET *D*-tagged molecules. *f*_*nonFRET*_ can be transformed into the molar fraction of the non-FRET subpopulation, *x*_*nonFRET*_, using the corresponding *D* mean photon nanotimes. The relation between *x*_*nonFRET*_ and *f*_*nonFRET*_ is shown in eq. 7.

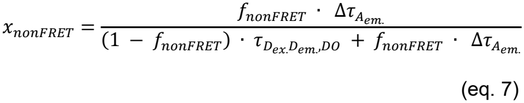

Here we demonstrate the utility of the above theoretical treatment using a simplified conceptual picture which assumes two distinct molecular scenarios in two different pixels of a PIE-FLIM-FRET image^35–39,53^ (Figure 1). This example illustrates how two pixels can have the same *D* mean photon nanotime, while differing in both *E* and the non-FRET molar fraction. Each pixel contains a single kinetically homogeneous FRET-engaged *D* subpopulation. In Pixel I, all *D*-tagged molecules undergo FRET with *E*=0.25. In Pixel II *D*-tagged molecules include two-thirds engaged in FRET with *E*=0.50, and a remaining one-third non-FRET fraction (Figure 1A). In such scenarios, these different molecular species contribute differently to *D* fluorescence, and their FRET-sensitized *A* fluorescence are not the same^25^. However, that difference may not appear directly in experimentally acquired *D* mean photon nanotime data but clearly be reflected in the difference between the two types of *A* mean photon nanotimes encoded in PIE measurements. Both pixels have a *D* mean photon nanotime of 3.0 ns (Figure 1B). However, the *A* mean photon nanotimes after *D* excitation are 5.0 and 4.0 ns, for the two pixels, respectively (Figure 1C). Subtracting the common directly excited *A* mean photon nanotime of 2.0 ns (Figure 1D) yields FRET-sensitized *A* fluorescence delays of 3.0 and 2.0 ns, respectively. These distinct delays distinguish the two scenarios, and, together with the *D* mean photon nanotime and the *D*-only reference lifetime, allow the estimation of *E* and the non-FRET *D* fraction (Figures 1E and 1F). Therefore, in cases such as the one illustrated here, the parameters derived through the above theoretical treatment, *i*.*e*., 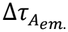, *E*_*app*._, *f*_*nonFRET*_, *x*_*nonFRET*_, should be considered as apparent parameters of an effective model comprising two subpopulations of *D*-tagged molecules.

**Figure 1:**
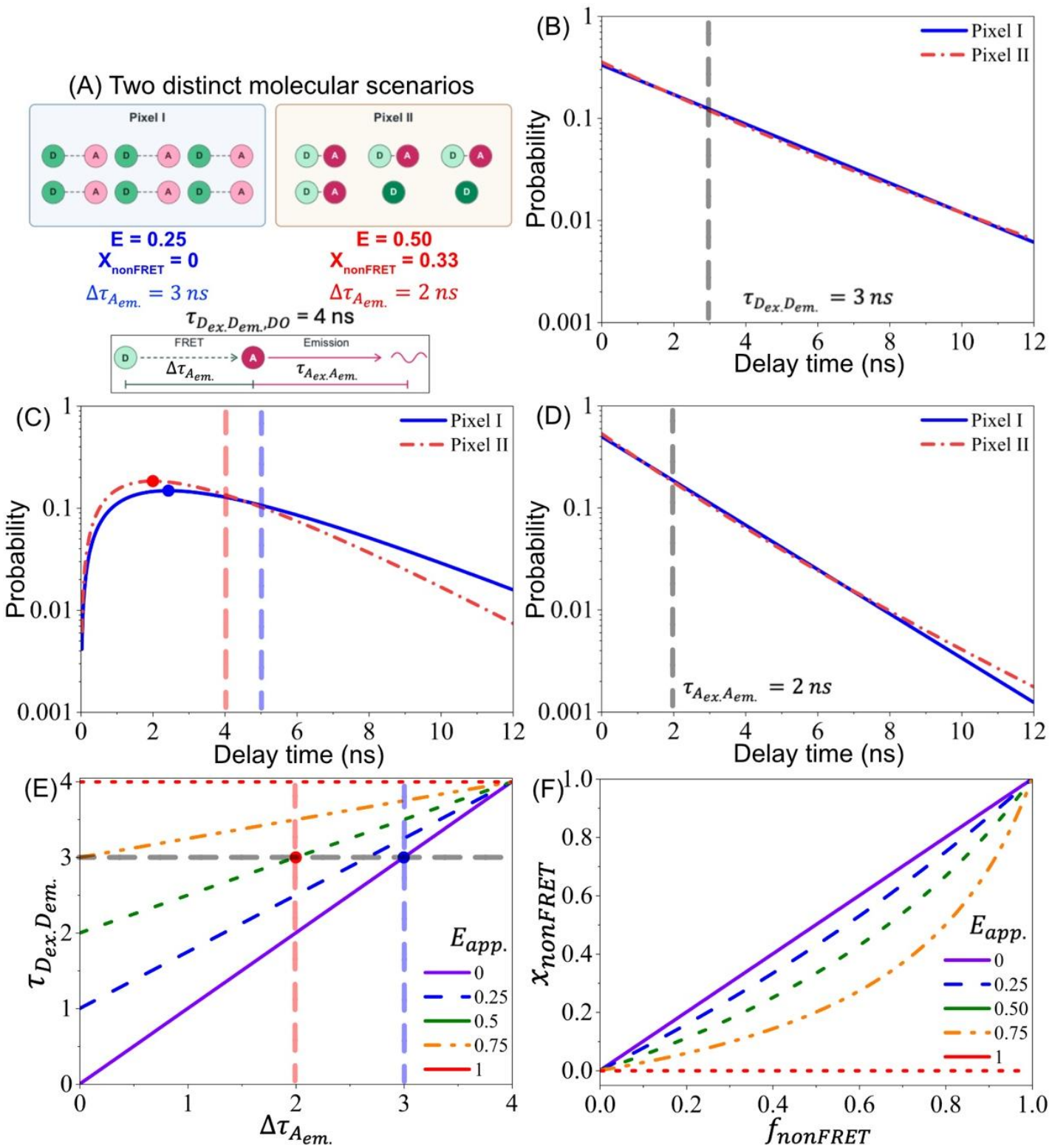
Disentangling FRET-engaged and non-FRET contributions using donor and FRET-sensitized acceptor mean fluorescence lifetimes acquired through PIE-FLIM. Analytical comparison of donor- and acceptor-based PIE-FLIM-FRET observables. We assume underlying donor (*D*) and acceptor (*A*) lifetimes of 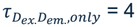 ns and 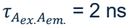, respectively. All curves and values were computed analytically. (A) Two image pixels with identical donor mean fluorescence lifetimes, 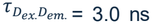, but different underlying molecular compositions. (B) Photon nanotime (delay time) distributions, or fluorescence decays, of donor fluorescence, (C) acceptor fluorescence following donor excitation and FRET-sensitization, (D) acceptor fluorescence following acceptor excitation (right). Vertical dotted lines mark the means of the distributions. The donor nanotime distributions of photons detected from the two types of pixels share a mean of 3.0 ns but differ in distribution shape: (i) mono-exponential in pixel I, and (ii) bi-exponential in pixel II. Their mean values alone therefore cannot discriminate between the pixels. In contrast, the means of FRET-sensitized acceptor fluorescence differ (5.0 vs. 4.0 ns). The means of directly-excited acceptor fluorescence are identical (2.0 ns). (E) 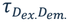 plotted against 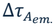. Each curve corresponds to fixed *E*_*App*_. It shows the contours of constant *f*_*nonFRET*_ gives their slopes as (1 − *f*_*nonFRET*_). At fixed donor-only mean, constant *E*_*App*_ corresponds to 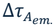 by the vertical lines, representing two image pixels from (A). (F) *x*_*nonFRET*_ plotted against *f*_*nonFRET*_. Each curve corresponds to a fixed *E*_*App*_. At a given *f*_*nonFRET*_, increasing *E*_*App*_ decreases *x*_*nonFRET*_, because FRET-engaged donor-tagged molecules contribute fewer donor photons per molecule.

The theoretical framework above applies regardless of how the mean fluorescence lifetime is estimated, and for all practical purposes using the mean photon nanotime is convenient for high-throughput FLIM-FRET imaging. Accordingly, we adopt mean photon nanotime-based fluorescence lifetime estimates to experimentally validate this framework in the following section.

### Experimental Utilization

To exemplify the method on a biological specimen, we examined non-muscle actin and myosin IIA interactions in human SH-SY5Y neuroblastoma cells, prepared and measured as described in a previous study^37^. Cells were immunostained for non-muscle myosin IIA using Alexa Fluor 594-conjugated antibodies, acting as *A* tags, and F-actin with iFluor 488–phalloidin as *D* tags, enabling FRET between the closest *D*s and *A*s within closely associated F-actin and myosin IIA. Parallel *D*- and *A*-only control samples were also prepared. The FRET signal directly reports nm-scale proximity between the *D*- and *A*-tagged proteins, indicative of biomolecular interactions.

PIE-FLIM-FRET imaging measurements were carried out. Sample preparation, Imaging and overview of the data analysis pipeline are outlined in STAT Methods. A detailed description of data analysis workflow is provided in Supplemental Information S1.

We used the singly labeled SH-SY5Y cells to establish reference fluorescence timings and compare two mean fluorescence lifetime estimates: (i) intensity-weighted mean fluorescence lifetimes obtained from best-fit values of fluorescence components from fluorescence decay model-fitting, ⟨*τ*⟩_*int*_, and (ii) background-corrected mean photon nanotimes, ⟨*t*⟩_*G*_ (Figure 2, eqs. S3, S5). ⟨*τ*⟩_*int*_ are shown (Figure 2B, G) and can be compared to ⟨*t*⟩_*G*_ imgaes (Figure 2C, H) for *D*-only (Figure 2B, C) and *A*-only (Figure 2G, H) samples, respectively. In addition to comparing images of estimates of mean fluorescence lifetimes, intensity-weighted mean fluorescence lifetime images (pixel intensity as brightness with mean fluorescence lifetime as color hue) can also be compared (Figure 2D, E, I, J). Intensity weighting preserves the morphological context, retains cellular architecture and boundaries alongside the fluorescence lifetime contrast. We compared the pixel-wise fluorescence lifetime distributions obtained from both analytical approaches and observed close agreement between the ⟨*τ*⟩_*int*_ and ⟨*t*⟩_*G*_ estimates of mean fluorescence lifetimes for both the *D*- and *A*-only reference samples (Supplemental Figure S1). Accordingly, all downstream estimations of mean fluorescence lifetimes and associated FRET parameters in the *D*-*A* tagged cellular specimens were performed using the background-corrected mean photon nanotime ⟨*t*⟩_*G*_ approach. We found that 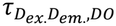 is 3.55 ns, and 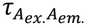 is split to two values in two different cellular regions, 2.31 ns in cytoplasmic regions, and 2.67 ns in nuclear regions.

**Figure 2.**
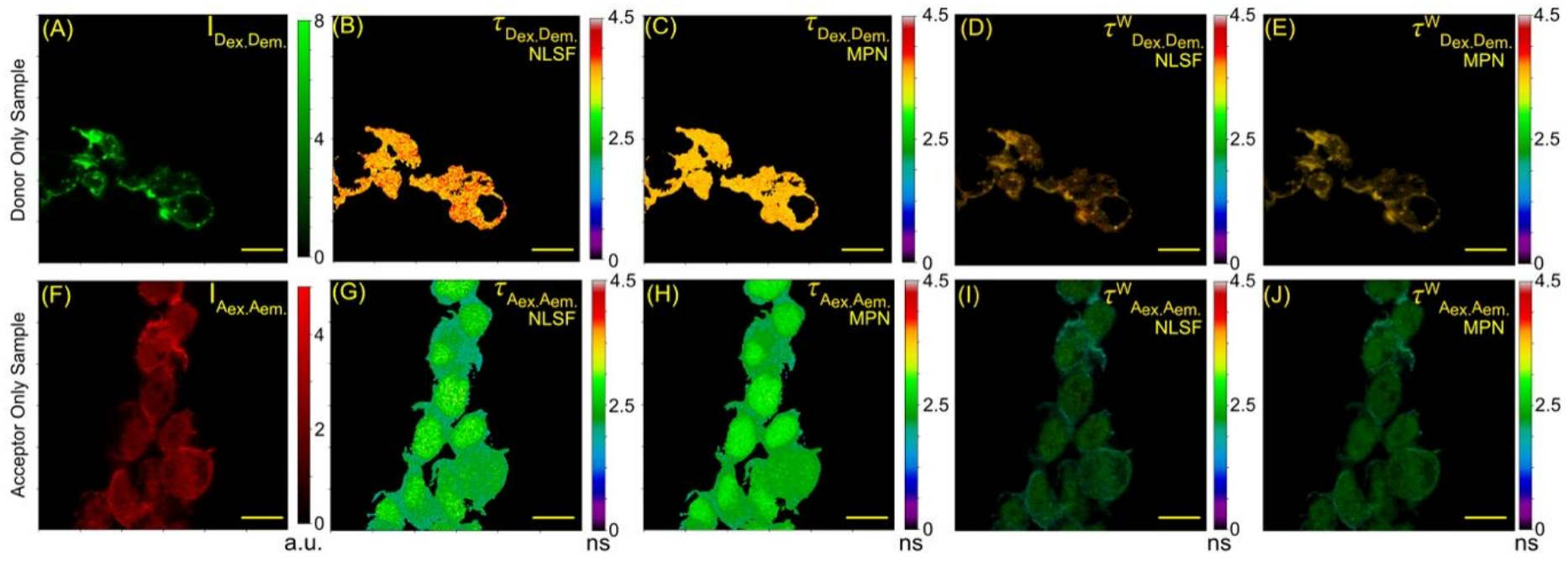
Fluorescence intensity and lifetime images obtained from reference samples: (A-E) SH-SY5Y cells tagging non-muscle F-actin with iFluor 488-phalloidin donor-only, or (F-J) myosin IIA with Alexa Fluor 594-conjugated antibody acceptor-only (bottom panel, F-J). Shown are fluorescence intensity images (A, F), mean fluorescence lifetime images ⟨*τ*⟩_*int*_ estimated via model-fitting of fluorescence decays, nonlinear square fitting (NLSF) (B, G), or ⟨*t*⟩_*G*_ estimated via calculating the mean photon nanotime (MPN) (C, H), and their corresponding intensity-weighted mean fluorescence lifetime images calculated through NLSF and mean photon nanotime (D, I, and E, J, respectively). Scale bars 10 µm; 60x60 µm^2^; 512x512 pixels; pixel dwell time 0.5

Next, we continued to samples tagged with both *D* and *A* in a PIE-FLIM-FRET experiment (Figure 3). We display intensity 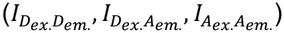 and mean photon nanotime 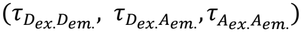 images for the *D*-*A* tagged sample. The intensity images reveal distinct localizations of *D*- and *A*-tagged molecules within their respective detection channels, accompanied by a faint fluorescence signal in the FRET-sensitized *A* fluorescence detection channel 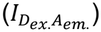, with higher values of *A* mean photon nanotimes after *D* excitation 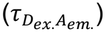 relative to direct excitation 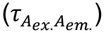. Mean photon nanotime values of 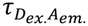 (Figure 3E) are consistently greater than those of 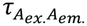 (Figure 3F), providing a clear signature of FRET. However, when visually inspecting the *D* mean photon nanotime values, 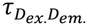 (Figure 3D), we identify that the values are lower than those in the *D*-only reference, 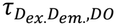, but not by much (Supplemental Figure S2). This suggests only a small reduction in *D* fluorescence lifetime despite the presence of *A*, i.e despite the clear contribution to FRET. The delay in the *A* mean photon nanotime following *D* excitation, quantified (using eq. 3) as 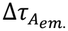 and displayed in Figure 3J serves as the most sensitive and unambiguous fluorescence lifetime indicator of FRET.

**Figure 3.**
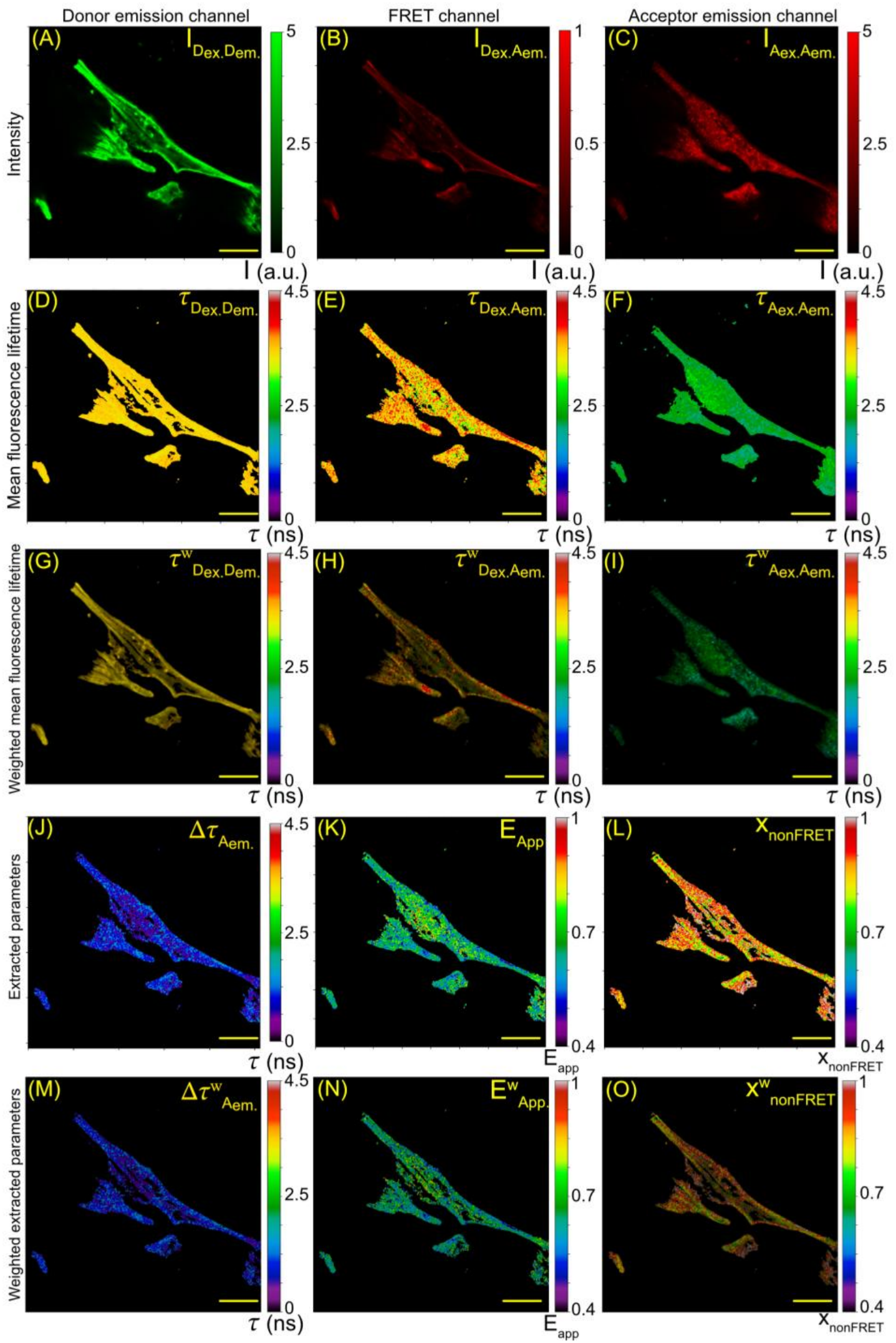
PIE-FLIM intermolecular FRET images of F-actin and non-muscle myosin IIA in SH-SY5Y cells. F-actin was tagged with iFluor 488–phalloidin as donors, and non-muscle myosin IIA was tagged with Alexa Fluor 594-conjugated antibodies as acceptors. (A-C) Fluorescence intensity images of donor following donor excitation (donor fluorescence channel; A), acceptor following donor excitation and FRET-sensitization (FRET channel; B), and acceptor following direct acceptor excitation (acceptor fluorescence channel; C), and the (D-F) corresponding mean photon nanotime images, and the (G-I) intensity-weighted mean photon nanotime images. (J-L) Images of the acceptor mean photon nanotime delay 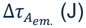, the apparent FRET efficiency *E*_*App*_ (K), and the non-FRET molar fraction of donors, *x*_*nonFRET*_ (L), respectively, and (M-O) their respective intensity-weighted images. In the intensity-weighted images, hue encodes the underlying parameter, and brightness encodes the display weight. Scale bars 10 µm; 60x60 µm^2^; 512x512 pixels; pixel dwell time 0.5 ms.

This experimental observation proposes an explanation for the discrepancy, 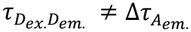, which actually indicates that the doubly tagged *D*-*A* cellular samples contain substantial pixel-wise fraction of non-FRET *D*-tagged molecules, which reduce the contribution of the FRET-engaged *D* subpopulation, 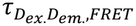. In such a scenario, any FRET efficiency estimates based solely on *D* fluorescence lifetime data without a proper fluorescence lifetime component analysis would be erroneous. This sample provides a classic example where the theoretical framework established above applies directly, allowing the apparent FRET efficiency to be determined from the *A* mean fluorescence lifetime delay, 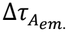.

The apparent FRET efficiency quantified from 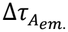 and 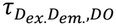 (using eq. 4) as *E*_*App*_ (Figure 3K). Additionally, the non-FRET fraction, *x*_*nonFRET*_, is quantified (using eqs. 6-7; Figure 3L). We also display the intensity-weighted images of 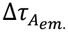, *E*_*App*_, *x*_*nonFRET*_ (Figure 3M-O). The weighting factors for the intensity-weighted apparent FRET efficiency, and the non-FRET molar fraction images are the total fluorescence intensity following *D* excitation, and the *D* fluorescence intensity factored by the non-FRET molar fraction, respectively. The distribution of intensity-weighted parameters remains almost identical to the unweighted ones for all the measured fluorescence lifetimes and lifetime-based FRET-associated (derived) parameters (Supplemental Figure S3). The *E*_*App*_ intensity-weighted images reveal that, in *D*-*A* tagged SH-SY5Y cells, regions of elevated *E*_*App*_ (0.6-0.8) overlap with phalloidin-labeled filamentous structures. This spatial correspondence is consistent with nanoscale proximity between *D*-tagged phalloidin bound to F-actin and *A*-tagged fluorophores carried by antibodies bound to non-muscle myosin IIA. Additionally, these regions notably coincide with regions exhibiting a low molar fraction of non-FRET *D*-tagged molecules (*x*_*nonFRET*_ ). This observation is consistent with the known structural models showing that non-muscle myosin II assemblies organize along the central regions of actin filaments^54,55^. To assess reproducibility, we analyzed additional *D*-*A* doubly tagged cellular samples and observed consistent results across replicates (Supplemental Figures S4-S6). Independent measurements of the *Lk* and *Dir* crosstalk coefficients confirmed that their contributions are negligible in our PIE-FLIM recordings using our setup with the *D*- and *A*-fluorophores, and 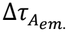 images show no discernible change after *Lk* and *Dir* corrections (Supplemental Figure S7, Supplemental Appendices 2-3, Table S1).

Nevertheless, while interpreting these images, one should consider that the FRET readout depends on the separation and relative orientation of the fluorophores, which are influenced by the positions of bound phalloidin and the antibody-linked multiple dyes relative to their targets. Accessibility of phalloidin-binding sites and myosin IIA epitopes also determines which molecules contribute to the signal. The images therefore report proximity between a subset of *D*- and *A*- fluorescent tags that are within the FRET range out of all *D* and *A* fluorophores in the foci of actin-myosin interaction, sampled by this immunofluorescence staining scheme. The high molar fraction of non-FRET *D*-tagged molecules likely reflects the combined effects of the staining strategy and steric accessibility.

## DISCUSSION

In FLIM-FRET measurements, the amplitude-weighted the donor (*D*) mean fluorescence lifetime, ⟨*τ*⟩_*amp*_, is commonly used in fluorescence lifetime-based estimates of the FRET efficiency (*E*). However, a homogeneous excited-state population exhibits a single fluorescence lifetime component, which can explain how different weighting schemes of mean fluorescence lifetimes can collapse into one value. In such conditions, mean fluorescence lifetimes can be estimated directly by calculating the background-corrected mean photon nanotimes, ⟨*t*⟩_*G*_, using the detected photon nanotimes directly (Supplemental Information S1, Supplemental Appendix 4). In this work we have shown the utilization of mean photon nanotimes in PIE-FLIM-FRET imaging as a fitless approach. In the context of intermolecular FRET, we investigated the possibility of FRET-engaged and non-FRET subpopulations of *D*-tagged molecules co-existing at the single pixel level and how this heterogeneity may impact the apparent mean FRET efficiency. Under this simplified model, where all subpopulations share the same *D*-only fluorescence lifetime, each of the two subpopulations can be treated as a kinetically homogeneous one, exhibiting an underlying mono-exponential fluorescence decay. In the presence of an acceptor (*A*), with *D*-*A* proximities that support energy transfer, FRET adds a nonradiative *D* excited-state decay pathway without changing the radiative rate. As a result, unquenched and weakly quenched *D*-tagged molecules undergo fluorescence with more *D* photons per excitation than strongly quenched *D*-tagged molecules do. Thus, we estimate mean photon nanotimes in the *D*_*ex*._*D*_*em*._ photon stream, which is analogous to the intensity-weighted mean fluorescence lifetime. The mean photon nanotime of the *D*_*ex*._*D*_*em*._ photon stream reflects the weighted average of the subpopulation contributions. The FRET-sensitized *A* excited-state population can also be treated as kinetically homogeneous, since only the FRET-engaged *D* subpopulation drives FRET-sensitized *A* fluorescence, and *As* may exhibit any type of excited-state depopulation decay. Thus, we estimate mean photon nanotimes for the *D*_*ex*._*A*_*em*._ and *A*_*ex*._*A*_*em*._ photon streams and subsequently calculate the FRET-associated *A* fluorescence lifetime delay, 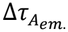. Thus, under the above-considered two *D*-tagged subpopulations model, the mean photon nanotime estimates provide a well-defined observable for characterizing energy-transfer kinetics and estimating the apparent FRET efficiency, *E*_*app*._, and the molar fraction of *D*-tagged molecules not undergoing FRET, *x*_*nonFRET*_ . The latter, explains the potential discrepancy between *D*- and *A*-derived FRET parameters oftentimes encountered in intermolecular FLIM-FRET imaging.

Beyond the simplified two subpopulation model, however, a pixel may contain multiple FRET-engaged states with distinct mean *E* values, such as due to conformational ensembles, receptor dimers and higher-order oligomers with varied *D*-*A* arrangements, or distinct biomolecular complex organizations. Under these conditions, both the *A* mean photon nanotime following *D* excitation and FRET-sensitization, 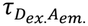, and the FRET-associated *A* fluorescence lifetime delay, 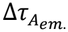, are weighted by the contribution of respective FRET-engaged states. Accordingly, the resulting *E*_*app*._ represents an *A*-photon-weighted apparent FRET efficiency.

Direct model-independent fitting-free estimation of pixel-wise mean photon nanotimes is particularly advantageous when detected photon counts are too low to resolve individual decay components reliably, whether per pixel in FLIM-FRET imaging or per burst in single-molecule/cell measurements. Under such limited and sparse photon detection statistics, individual fitted decay components become poorly constrained and cause erroneous weighting, which bias fluorescence lifetime estimates. Although estimation precision still depends on photon statistics, background subtraction, and timing corrections, we generally recommend in FLIM imaging >50 photons per detection channel per pixel to maintain accuracy. Even when photon counts are larger, this approach offers substantially higher-throughput analysis, more than iterative multi-exponential fitting, which requires computationally demanding optimization at every pixel and therefore scales poorly across large fields of view. Thus pixel-wise mean photon nanotime estimation offers a practical alternative for FLIM-FRET image analysis across large fields of view. Notably, for an ideal multi-exponential decay, mean photon nanotimes, ⟨*t*⟩_*G*_, are equivalent to the intensity-weighted mean fluorescence lifetimes, ⟨*τ*⟩_*int*_, obtained from fluorescence lifetime components in analyses of time-resolved fluorescence decay fitting, and align with phasor component analysis, which models mixtures as fractional-intensity-weighted phasor combinations; all representing the same underlying physical quantity, *i*.*e*., the mean timescale over which the excited-state depopulates. Importantly, we introduce the use of a background-corrected mean photon nanotime that provides accurate estimates of ⟨*τ*⟩_*int*_ even with sparse photon counts.

Intermolecular FRET imaging in immunofluorescently-tagged cells is usually discouraged, especially for quantitative FLIM-FRET, because antibodies (Abs) are large probes typically labeled with multiple fluorophores. Their size can exceed the effective FRET distance, randomize *D*-*A* orientation, and introduce multivalency-driven clustering or variable tagging stoichiometry, which can introduce artifacts between FRET signal and apparent molecular proximity. Consequently, Ab-stained samples readily generate a heterogeneous mixture of FRET-engaged and non-FRET *D*-tagged molecules, rendering apparent FRET efficiency estimates based solely on *D* fluorescence lifetime changes prone to error. Nevertheless, even in immunofluorescently-tagged samples, applying our analytical framework estimating the apparent FRET efficiency from the FRET-sensitized *A* fluorescence lifetime delay, together with the *D*-only reference fluorescence lifetime helps decouple the small fraction of the FRET-engaged signal in the presence of a large non-FRET fraction. Going beyond estimating the apparent FRET efficiencies in such samples, towards estimating *D*-*A* proximities is still difficult, because even the subset of *D*s and *A*s engaged in FRET may include more than one fluorophore pair.

The approach presented here can be utilized in other intermolecular FRET realizations. Specifically for imaging, we have recently reported intermolecular interactions between several biomolecules showing images of the FRET-sensitized *A* fluorescence lifetime delay parameter^38,39^ in PIE-FLIM acquisitions. Knowing the *D*-only fluorescence lifetime can assist in reporting such results as the apparent FRET efficiency, and the *D* mean photon nanotimes can further assist quantifying the FRET-engaged and non-FRET molar fractions. Moreover, the same approach that is employed here per image pixel, can be reported in PIE-typed measurements of single-molecule, single-particle, or single-cell photon bursts. Indeed, we have recently used this approach in measuring the photosynthesis light harvesting-related autofluorescence single cell photon bursts of certain unicellular algae cells in laminar flow through a microfluidic channel^56^. Since different detection channels report the fluorescence of a different set of pigments along the main light harvesting system in these species, namely the phycobilisome, and since the funneling of excitation energy between the groups of pigments occurs through a cascade of excitation energy transfer events, the differences in the photon streams can be converted using the approach of this work into apparent FRET efficiencies and fractions of FRET-engaged and non-FRET subpopulations per each single cell burst. In turn, this can assist in explaining phycobilisome subunit coupling and decoupling events.

The acquisition of *D* and *A* fluorescence following either *D* or *A* excitation using PIE-FLIM provides synchronously acquired complementary information regarding the FRET process. Our analytical approach decouples apparent mean FRET efficiency values of the FRET-engaged subpopulation from the non-FRET subpopulation without necessarily requiring the analysis of fluorescence lifetime components by using, for example, fitting of fluorescence decays to a sum-of-exponentials model. Given the increasing availability of fluorescence microscopes equipped with PIE and FLIM capabilities, the incorporation of FRET-sensitized *A* fluorescence into the analysis of FRET imaging may provide additional quantitative information that is not readily attainable from the analysis of *D* mean fluorescence lifetimes alone.

## RESOURCE AVAILABILITY

### Lead contact

Requests for further information and resources should be directed to and will be fulfilled by the lead contact, Eitan Lerner.

### Materials availability

This study did not generate new unique reagents.

### Data and code availability

The raw PIE-FLIM data of actin-myosin measurements and the Jupyter Notebook based Python codes are provided over Zenodo, DOI: 10.5281/zenodo.25604331.

## ACKNOWLEDGEMENTS

This work was supported by the Israel Science Foundation (ISF) (556/22 to E.L.), the Israel Innovation Authority (84873 to E.L.), the Planning and Budgeting Committee (PBC) Israel Program for Marine Research Centers (2024-2028) to the Project “Bridging the variability gaps to resolve the long-term impacts of climate change on the SE Levantine basin: development and networking of advanced marine research infrastructures” (to E.L.), the Volkswagen Foundation (0200195-03 to E.L.), and the Racah Nano Venture Fund (to E.L.). D.R. is supported by the Golda Meir Postdoctoral Fellowship.

## AUTHOR CONTRIBUTIONS

Conceptualization, D.R., E.L.; methodology, D.R., A.H., and E.L.; Investigation, D.R., A.H., and E.L.; writing – original draft, D.R., E.L.; writing – review & editing, D.R., A.H., and E.L..; funding acquisition, D.R., E.L..; resources, E.L.; supervision, E.L.

## SUPPLEMENTAL INFORMATION

Supplemental Information provides the working principles and Python-based computational workflow for data analysis and image visualization (Supplemental Information S1); mathematical derivations of FRET-associated acceptor fluorescence lifetime delay (Appendix 1); theoretical analyses of crosstalk in intensity- and lifetime-based FRET imaging (Appendices 2 and 3); experimental background estimation (Appendix 4); supplementary validation and comparison of fluorescence lifetime estimation approaches; intensity-weighted parameter distributions; additional cellular replicate data; experimental assessment of crosstalk corrections (Figures S1-S7) ; and recommended fluorophore pairs and spectral configurations for PIE-FLIM-FRET imaging (Table S1).

## METHOD DETAILS

### Sample preparation and PIE-FLIM-FRET imaging

Samples were prepared as previously described by Razvag *et al*^37^. In short, human SH-SY5Y neuroblastoma cells were maintained at 37 °C in 5% CO_2_ in DMEM/F12 supplemented with 10% fetal bovine serum, 1% L-glutamine, 1% penicillin-streptomycin, 1% sodium pyruvate, and 1% nonessential amino acids. Two days before imaging, cells were trypsinized and seeded directly into 8-well µ-Slides (Ibidi). Cells were rinsed with phosphate-buffered saline (PBS), fixed in 4% formaldehyde in PBS for 15 min at room temperature, permeabilized with 0.1% Triton X-100 in PBS for 10 min, and blocked with 1% bovine serum albumin (BSA) in PBS for 30 min. Cells were washed three times with PBS after each step. To label non-muscle myosin IIA, cells were incubated for 1 h with a rabbit anti–non-muscle myosin IIA primary antibody (0.1 mg/mL in 1% BSA), followed by three PBS washes. Cells were then incubated for 1 h in the dark with Alexa Fluor 594-conjugated goat anti-rabbit IgG (FRET acceptor) and iFluor 488-phalloidin (1:1,000 dilution, FRET donor) to label F-actin. After three final PBS washes, samples were imaged by laser-scanning PIE-FLIM.

PIE-FLIM-FRET measurements were carried out as previously described by Razvag *et al*^37^ using 488 and 532 nm picosecond pulsed diode lasers as two PIE sources, both operating at 20 MHz, having the photodiode signal of one pulsed source serve as the STOP signal, and the detectors’ signals, reporting single photon detection times, as the START in a Becker & Hickl (B&H) time-correlated single photon counting (TCSPC) card. Two single photo hybrid photomultiplier detectors were used for detecting donor and acceptor fluorescence photons following proper spectral splitting and filtering. Data for images were acquired through laser scanning. For more information, see Razvag *et al*^37^.

### Overview of the data analysis pipeline

Time-domain FLIM data acquired with the ISS™ system and associated B&H metadata were converted into calibrated four-dimensional photon-count arrays indexed by detection channel, vertical and horizontal pixel coordinates, and photon detection-time bin. Detection channel-specific fluorescence intensity images and spatially integrated decay histograms were generated. The arrays were saved in NumPy NPZ format for downstream analysis.

We isolated the laser-specific PIE-FLIM signals using user-defined time gates referenced to the corresponding excitation pulses. Optional temporal binning combined adjacent time bins, and overlapping spatial binning pooled photon counts from neighboring pixels around each pixel center while retaining the original image grid. The same preprocessed histograms were analyzed by mono- and/or biexponential decay fitting and by direct calculation of mean photon nanotimes. Using a common dataset allowed the resulting mean fluorescence lifetime estimates, determined from two different analytical approaches, to be compared directly. A detailed description of the data conversion, preprocessing, and Python-based analysis workflow is provided in Supplemental Information S1.

### QUANTIFICATION AND STATISTICAL ANALYSIS

All data processing, statistical analyses, and image visualization were performed using custom-developed Python workflows implemented in a Jupyter Notebook environment, primarily utilizing NumPy, Matplotlib, and ipywidgets. Pixel-wise fluorescence lifetimes were estimated using iteratively reweighted nonlinear least-squares model-fitting of fluorescence decays, evaluated via residual distributions and reduced chi-square statistics or model-independent, background-corrected mean photon nanotime calculations. Spatial heterogeneity in experimentally-obtained fluorescence parameters and derived FRET-associated parameters were characterized using full pixel-wise distributions (normalized to relative percentages or probability densities) alongside unweighted and intensity-weighted means. Parameter value distributions/histograms rather than summary statistics (through measures of central tendency, dispersion) preserves information about distribution shape and underlying sub-pixel parameter heterogeneity. To improve photon statistics, overlapping 3 × 3-pixel spatial binning was applied; pixels with <100 photons, insufficient net fluorescence counts, or nonfinite parameter values were excluded from the corresponding analyses. Since these analyses aimed at capturing spatial heterogeneity rather than population-level inference, standard error of the mean (SEM) and confidence intervals were not computed across individual pixels. Examples of cell pixel-wise analyses are shown for four replicate cells tagged with both donors and acceptors for intermolecular FRET imaging (n = 4; Figure 3, Figures S4-S6). Further details of the computational methodologies, statistical weighting procedures, background correction, and data inclusion and exclusion criteria are provided in Supplemental Information S1 and Appendix 4.

## REFERENCES

1. Förster, T. (1948). Zwischenmolekulare Energiewanderung und Fluoreszenz. Ann. Phys. 437, 55–75. 10.1002/andp.19484370105.

2. Stryer, L., and Haugland, R.P. (1967). Energy transfer: a spectroscopic ruler. Proc. Natl. Acad. Sci. 58, 719–726. 10.1073/pnas.58.2.719.

3. Lerner, E., Cordes, T., Ingargiola, A., Alhadid, Y., Chung, S., Michalet, X., and Weiss, S. (2018). Toward dynamic structural biology: Two decades of single-molecule Förster resonance energy transfer. Science 359, eaan1133–eaan1133. 10.1126/science.aan1133.

4. Harpur, A.G., Wouters, F.S., and Bastiaens, P.I.H. (2001). Imaging FRET between spectrally similar GFP molecules in single cells. Nat. Biotechnol. 19, 167–169. 10.1038/84443.

5. Brzostowski, J.A., Meckel, T., Hong, J., Chen, A., and Jin, T. (2009). Imaging Protein-Protein Interactions by Förster Resonance Energy Transfer (FRET) Microscopy in Live Cells. Curr. Protoc. Protein Sci. 56, 19.5.1-19.5.12. 10.1002/0471140864.ps1905s56.

6. Margineanu, A., Chan, J.J., Kelly, D.J., Warren, S.C., Flatters, D., Kumar, S., Katan, M., Dunsby, C.W., and French, P.M.W. (2016). Screening for protein-protein interactions using Förster resonance energy transfer (FRET) and fluorescence lifetime imaging microscopy (FLIM). Sci. Rep. 6, 28186. 10.1038/srep28186.

7. Silvernail, I., Morgan, A.N., Gordon, K., Kerr, A.N., Borgognoni, K., Atisa, A.M., Clark, B.S., Castaneda, J.F., Stanley, R.E., and LeBlanc, S.J. (2025). Quantitative single-molecule FLIM and PIE-FRET imaging of biomolecular systems. BMC Methods 2, 27. 10.1186/s44330-025-00048-1.

8. Paul, M.D., and Hristova, K. (2019). The RTK Interactome: Overview and Perspective on RTK Heterointeractions. Chem. Rev. 119, 5881–5921. 10.1021/acs.chemrev.8b00467.

9. Kankanamge, D., Ratnayake, K., Senarath, K., Tennakoon, M., Harmon, E., and Karunarathne, A. (2019). Optical approaches for single-cell and subcellular analysis of GPCR–G protein signaling. Anal. Bioanal. Chem. 411, 4481–4508. 10.1007/s00216-019-01774-6.

10. Li, W., Geng, C., and Liu, B. (2018). Visualization of synaptic vesicle dynamics with fluorescence proteins. Folia Neuropathol. 56, 21–29. 10.5114/fn.2018.74656.

11. Parsons, M., Vojnovic, B., and Ameer-Beg, S. (2004). Imaging protein–protein interactions in cell motility using fluorescence resonance energy transfer (FRET). Biochem. Soc. Trans. 32, 431–433. 10.1042/bst0320431.

12. Evans, S.K., Aiello, D.P., and Green, M.R. (2006). Fluorescence resonance energy transfer as a method for dissecting in vivo mechanisms of transcriptional activation. Biochem. Soc. Symp., 217–224.

13. Majumder, M., and Palanisamy, V. (2021). Compendium of Methods to Uncover RNA-Protein Interactions In Vivo. Methods Protoc. 4, 22. 10.3390/mps4010022.

14. Verveer, P.J., Squire, A., and Bastiaens, P.I.H. (2000). Global Analysis of Fluorescence Lifetime Imaging Microscopy Data. Biophys. J. 78, 2127–2137. 10.1016/S0006-3495(00)76759-2.

15. Verveer, P.J., and Bastiaens, P.I.H. (2003). Evaluation of global analysis algorithms for single frequency fluorescence lifetime imaging microscopy data. J. Microsc. 209, 1–7. 10.1046/j.1365-2818.2003.01093.x.

16. Pelet, S., Previte, M.J.R., Laiho, L.H., and So, P.T.C. (2004). A Fast Global Fitting Algorithm for Fluorescence Lifetime Imaging Microscopy Based on Image Segmentation. Biophys. J. 87, 2807–2817. 10.1529/biophysj.104.045492.

17. Barber, P.R., Ameer-Beg, S.M., Gilbey, J., Carlin, L.M., Keppler, M., Ng, T.C., and Vojnovic, B. (2008). Multiphoton time-domain fluorescence lifetime imaging microscopy: practical application to protein– protein interactions using global analysis. J. R. Soc. Interface 6, S93–S105. 10.1098/rsif.2008.0451.focus.

18. Grecco, H.E., Roda-Navarro, P., and Verveer, P.J. (2009). Global analysis of time correlated single photon counting FRET-FLIM data. Opt. Express 17, 6493–6508. 10.1364/OE.17.006493.

19. Walther, K.A., Papke, B., Sinn, M.B., Michel, K., and Kinkhabwala, A. (2011). Precise measurement of protein interacting fractions with fluorescence lifetime imaging microscopy. Mol. Biosyst. 7, 322–336. 10.1039/C0MB00132E.

20. Warren, S.C., Margineanu, A., Alibhai, D., Kelly, D.J., Talbot, C., Alexandrov, Y., Munro, I., Katan, M., Dunsby, C., and French, P.M.W. (2013). Rapid Global Fitting of Large Fluorescence Lifetime Imaging Microscopy Datasets. PLOS ONE 8, e70687. 10.1371/journal.pone.0070687.

21. Kudryavtsev, V., Felekyan, S., Woźniak, A.K., König, M., Sandhagen, C., Kühnemuth, R., Seidel, C.A.M., and Oesterhelt, F. (2007). Monitoring dynamic systems with multiparameter fluorescence imaging. Anal. Bioanal. Chem. 387, 71–82. 10.1007/s00216-006-0917-0.

22. Clayton, A.H.A., Hanley, Q.S., and Verveer, P.J. (2004). Graphical representation and multicomponent analysis of single-frequency fluorescence lifetime imaging microscopy data. J. Microsc. 213, 1–5. 10.1111/j.1365-2818.2004.01265.x.

23. Digman, M.A., Caiolfa, V.R., Zamai, M., and Gratton, E. (2008). The Phasor Approach to Fluorescence Lifetime Imaging Analysis. Biophys. J. 94, L14–L16. 10.1529/biophysj.107.120154.

24. Caiolfa, V.R., Zamai, M., Malengo, G., Andolfo, A., Madsen, C.D., Sutin, J., Digman, M.A., Gratton, E., Blasi, F., and Sidenius, N. (2007). Monomer–dimer dynamics and distribution of GPI-anchored uPAR are determined by cell surface protein assemblies. J. Cell Biol. 179, 1067–1082. 10.1083/jcb.200702151.

25. Hinde, E., Digman, M.A., Welch, C., Hahn, K.M., and Gratton, E. (2012). Biosensor Förster resonance energy transfer detection by the phasor approach to fluorescence lifetime imaging microscopy. Microsc. Res. Tech. 75, 271–281. 10.1002/jemt.21054.

26. Hinde, E., Digman, M.A., Hahn, K.M., and Gratton, E. (2013). Millisecond spatiotemporal dynamics of FRET biosensors by the pair correlation function and the phasor approach to FLIM. Proc. Natl. Acad. Sci. 110, 135–140. 10.1073/pnas.1211882110.

27. Leray, A., Padilla-Parra, S., Roul, J., Héliot, L., and Tramier, M. (2013). Spatio-Temporal Quantification of FRET in Living Cells by Fast Time-Domain FLIM: A Comparative Study of Non-Fitting Methods. PLOS ONE 8, e69335. 10.1371/journal.pone.0069335.

28. Henryk Szmacinski, Vladimir Toshchakov, and Joseph R. Lakowicz (2014). Application of phasor plot and autofluorescence correction for study of heterogeneous cell population. J. Biomed. Opt. 19, 046017. 10.1117/1.JBO.19.4.046017.

29. Lou, J., Scipioni, L., Wright, B.K., Bartolec, T.K., Zhang, J., Masamsetti, V.P., Gaus, K., Gratton, E., Cesare, A.J., and Hinde, E. (2019). Phasor histone FLIM-FRET microscopy quantifies spatiotemporal rearrangement of chromatin architecture during the DNA damage response. Proc. Natl. Acad. Sci. 116, 7323–7332. 10.1073/pnas.1814965116.

30. Smith, J.T., Sinsuebphon, N., Rudkouskaya, A., Michalet, X., Intes, X., and Barroso, M. (2023). In vivo quantitative FRET small animal imaging: Intensity versus lifetime-based FRET. Biophys. Rep. 3, 100110. 10.1016/j.bpr.2023.100110.

31. Borst, J.W., Laptenok, S.P., Westphal, A.H., Kühnemuth, R., Hornen, H., Visser, N.V., Kalinin, S., Aker, J., van Hoek, A., Seidel, C.A.M., et al. (2008). Structural Changes of Yellow Cameleon Domains Observed by Quantitative FRET Analysis and Polarized Fluorescence Correlation Spectroscopy. Biophys. J. 95, 5399–5411. 10.1529/biophysj.107.114587.

32. Laptenok, S.P., Borst, J.W., Mullen, K.M., van Stokkum, I.H.M., Visser, A.J.W.G., and van Amerongen, H. (2010). Global analysis of Förster resonance energy transfer in live cells measured by fluorescence lifetime imaging microscopy exploiting the rise time of acceptor fluorescence. Phys. Chem. Chem. Phys. 12, 7593–7602. 10.1039/B919700A.

33. Chen, W., Avezov, E., Schlachter, S.C., Gielen, F., Laine, R.F., Harding, H.P., Hollfelder, F., Ron, D., and Kaminski, C.F. (2015). A Method to Quantify FRET Stoichiometry with Phasor Plot Analysis and Acceptor Lifetime Ingrowth. Biophys. J. 108, 999–1002. 10.1016/j.bpj.2015.01.012.

34. Reissaus, C.A., Day, K.H., Mirmira, R.G., Dunn, K.W., Pavalko, F.M., and Day, R.N. (2020). PIE-FLIM Measurements of Two Different FRET-Based Biosensor Activities in the Same Living Cells. Biophys. J. 118, 1820–1829. 10.1016/j.bpj.2020.03.003.

35. Coucke, Q., Parveen, N., Fernández, G.S., Qian, C., Hofkens, J., Debyser, Z., and Hendrix, J. (2023). Particle-based phasor-FLIM-FRET resolves protein-protein interactions inside single viral particles. Biophys. Rep. 3, 100122. 10.1016/j.bpr.2023.100122.

36. Silvernail, I., Morgan, A.N., Gordon, K., Kerr, A.N., Borgognoni, K., Atisa, A.M., Clark, B.S., Castaneda, J.F., Stanley, R.E., and LeBlanc, S.J. (2025). Quantitative single-molecule FLIM and PIE-FRET imaging of biomolecular systems. BMC Methods 2, 27. 10.1186/s44330-025-00048-1.

37. Razvag, Y., Drori, P., Klemfner, S., Meshorer, E., and Lerner, E. (2025). FRETsael: Nanometer localization of biomolecular interactions using fluorescence lifetime imaging. Biophys. J. 124, 3380–3395. 10.1016/j.bpj.2025.02.017.

38. Madrer, N., Vaknine-Treidel, S., Zorbaz, T., Tzur, Y., Bennett, E.R., Drori, P., Suissa, N., Greenberg, D.S., Lerner, E., Soreq, E., et al. (2025). Pre-symptomatic Parkinson’s disease blood test quantifying repetitive sequence motifs in transfer RNA fragments. Nat. Aging 5, 868–882. 10.1038/s43587-025-00851-z.

39. Pushett, A., Maman, M., Dvir, E., Sun, X., Joron, K., Lerner, E., Nissim-Rafinia, M., Ram, O., Shifman, S., and Meshorer, E. (2026). Mutant Huntingtin disrupts global DNA methylation in human iPSC-derived cerebral organoids. Cell Rep. 45, 118447. 10.1016/j.celrep.2026.118447.

40. Yasuda, R., Harvey, C.D., Zhong, H., Sobczyk, A., van Aelst, L., and Svoboda, K. (2006). Supersensitive Ras activation in dendrites and spines revealed by two-photon fluorescence lifetime imaging. Nat. Neurosci. 9, 283–291. 10.1038/nn1635.

41. Chen, Y., Saulnier, J.L., Yellen, G., and Sabatini, B.L. (2014). A PKA activity sensor for quantitative analysis of endogenous GPCR signaling via 2-photon FRET-FLIM imaging. Front. Pharmacol. 5. 10.3389/fphar.2014.00056.

42. Ma, L., Jongbloets, B.C., Xiong, W.-H., Melander, J.B., Qin, M., Lameyer, T.J., Harrison, M.F., Zemelman, B.V., Mao, T., and Zhong, H. (2018). A Highly Sensitive A-Kinase Activity Reporter for Imaging Neuromodulatory Events in Awake Mice. Neuron 99, 665–679.e5. 10.1016/j.neuron.2018.07.020.

43. Lee, S.J., Chen, Y., Lodder, B., and Sabatini, B.L. (2019). Monitoring Behaviorally Induced Biochemical Changes Using Fluorescence Lifetime Photometry. Front. Neurosci. Volume 13-2019. 10.3389/fnins.2019.00766.

44. Laviv, T., Scholl, B., Parra-Bueno, P., Foote, B., Zhang, C., Yan, L., Hayano, Y., Chu, J., and Yasuda, R. (2020). In Vivo Imaging of the Coupling between Neuronal and CREB Activity in the Mouse Brain. Neuron 105, 799–812.e5. 10.1016/j.neuron.2019.11.028.

45. Gordon, G.W., Berry, G., Liang, X.H., Levine, B., and Herman, B. (1998). Quantitative Fluorescence Resonance Energy Transfer Measurements Using Fluorescence Microscopy. Biophys. J. 74, 2702–2713. 10.1016/S0006-3495(98)77976-7.

46. Miyawaki, A., Llopis, J., Heim, R., McCaffery, J.M., Adams, J.A., Ikura, M., and Tsien, R.Y. (1997). Fluorescent indicators for Ca2+based on green fluorescent proteins and calmodulin. Nature 388, 882–887. 10.1038/42264.

47. Leray, A., Padilla-Parra, S., Roul, J., Héliot, L., and Tramier, M. (2013). Spatio-Temporal Quantification of FRET in Living Cells by Fast Time-Domain FLIM: A Comparative Study of Non-Fitting Methods. PLOS ONE 8, e69335. 10.1371/journal.pone.0069335.

48. Yasuda, R., Harvey, C.D., Zhong, H., Sobczyk, A., van Aelst, L., and Svoboda, K. (2006). Supersensitive Ras activation in dendrites and spines revealed by two-photon fluorescence lifetime imaging. Nat. Neurosci. 9, 283–291. 10.1038/nn1635.

49. Bastiaens, P.I., and Jovin, T.M. (1996). Microspectroscopic imaging tracks the intracellular processing of a signal transduction protein: fluorescent-labeled protein kinase C beta I. Proc. Natl. Acad. Sci. 93, 8407–8412. 10.1073/pnas.93.16.8407.

50. Wouters, F.S., Bastiaens, P.I.H., Wirtz, K.W.A., and Jovin, T.M. (1998). FRET microscopy demonstrates molecular association of non-specific lipid transfer protein (nsL-TP) with fatty acid oxidation enzymes in peroxisomes. EMBO J. 17, 7179–7189. 10.1093/emboj/17.24.7179.

51. Padilla-Parra, S., Audugé, N., Coppey-Moisan, M., and Tramier, M. (2008). Quantitative FRET Analysis by Fast Acquisition Time Domain FLIM at High Spatial Resolution in Living Cells. Biophys. J. 95, 2976–2988. 10.1529/biophysj.108.131276.

52. Chung, H.S., Louis, J.M., and Gopich, I.V. (2016). Analysis of Fluorescence Lifetime and Energy Transfer Efficiency in Single-Molecule Photon Trajectories of Fast-Folding Proteins. J. Phys. Chem. B 120, 680–699. 10.1021/acs.jpcb.5b11351.

53. Hendrix, J., Schrimpf, W., Höller, M., and Lamb, D.C. (2013). Pulsed Interleaved Excitation Fluctuation Imaging. Biophys. J. 105, 848–861. 10.1016/j.bpj.2013.05.059.

54. Hu, S., Dasbiswas, K., Guo, Z., Tee, Y.-H., Thiagarajan, V., Hersen, P., Chew, T.-L., Safran, S.A., Zaidel-Bar, R., and Bershadsky, A.D. (2017). Long-range self-organization of cytoskeletal myosin II filament stacks. Nat. Cell Biol. 19, 133–141. 10.1038/ncb3466.

55. Meiring, J.C.M., Bryce, N.S., Lastra Cagigas, M., Benda, A., Whan, R.M., Ariotti, N., Parton, R.G., Stear, J.H., Hardeman, E.C., and Gunning, P.W. (2019). Colocation of Tpm3.1 and myosin IIa heads defines a discrete subdomain in stress fibres. J. Cell Sci. 132, jcs228916. 10.1242/jcs.228916.

56. Harris, P.D., Ben Eliezer, N., Keren, N., and Lerner, E. (2024). Phytoplankton cell-states: multiparameter fluorescence lifetime flow-based monitoring reveals cellular heterogeneity. FEBS J. 291, 4125–4141. 10.1111/febs.17237.

