## Supplemental Information for "Intermolecular FRET imaging using mean photon nanotimes in PIE-FLIM"


Debjit Roy[1], Ariel Hadad[1], Eitan Lerner[1,2,*]

[1] Department of Biological Chemistry, The Alexander Silberman Institute of Life Sciences, Faculty of Sciences, The Edmond J. Safra Campus, The Hebrew University of Jerusalem, 9190401, Jerusalem, Israel.

[2] The Center for Nanoscience and Nanotechnology, The Edmond J. Safra Campus, The Hebrew University of Jerusalem, Jerusalem, 9190401, Israel.

*Correspondence: Eitan.Lerner@mail.huji.ac.il

### Supplemental Text

#### *Supplemental Information S1: Data analysis and image visualization - working principle and Python-based computational workflow*

Multiple modular Python workflow was developed in an interactive Jupyter Notebook environment.

##### Code 1: TDFLIM to NPZ

###### *Conversion and preprocessing of time-resolved fluorescence imaging data*

We first convert raw time-domain fluorescence lifetime imaging microscopy (TDFLIM) data acquired using our setup employed through the ISS™ acquisition software and hardware, into a multidimensional numerical format suitable for subsequent quantitative analysis, with standalone interactive modules for data conversion, visualization, and export. Raw acquisition (.iss-tdflim) and metadata Becker & Hickl (B&H; .set) files were processed into a four-dimensional photon-count array, $H(c,y,x,k)$, where $c$ denotes the fluorescence detection channel, $y$ and $x$ the vertical and horizontal spatial coordinates, respectively, and $k$ the photon detection-time bin. This multi-dimensional array preserves the full time-resolved fluorescence photon histogram for every pixel and detection channel.

Converting the data into a multidimensional array supports processing large-volume FLIM datasets within manageable memory limits. Native spatial resolution was preserved, though it can be reduced when required via integer-block binning, *i.e.*, summing photon histograms across neighboring pixels independently for each fluorescence detection channel and photon detection-time bin. Spatial calibration was derived from the recorded field of view (FoV).

For preliminary inspection and quality control, we generated channel-specific fluorescence intensity images by summing the multidimensional photon-count array over the temporal dimension, and spatially integrated fluorescence decay histograms by summing over the spatial dimensions.

After visual inspection, reconstructed FLIM datasets were exported in NumPy’s .NPZ format, with optional compression, for downstream fluorescence lifetime estimation and quantitative analysis. Separating data conversion, visualization, and export avoided redundant computation and allowed repeated inspection and exporting without re-accessing the raw acquisition files.

##### *Code 2: NPZ analysis*

###### *Computational framework for model-dependent and model-independent FLIM analysis*

Code 2 is for quantitative time-domain FLIM analysis using the multi-dimensional NumPy NPZ photon-count dataset created in the previous step. The framework integrates two complementary approaches on this shared dataset: (i) model-dependent fluorescence lifetime estimation via mono- or multi-exponential decay fitting and (ii) model-independent estimation of mean photon nanotimes through direct calculation of temporal moments. Analyzing the same dataset with both methods enables direct comparison of the resulting mean fluorescence lifetime parameters.

###### *Data organization and preprocessing:*

Reconstructed FLIM datasets were imported in NumPy NPZ format, along with the photon-count array and its calibrated temporal axis. Before analysis, the input data was validated for dimensional consistency, numerical integrity, and temporal calibration. For our pulsed interleaved excitation (PIE)-FLIM measurements, excitation laser-specific fluorescence decays were isolated by defining independent detection-time windows across the full histogram, enabling selective analysis of fluorescence from each excitation pulse.

To accommodate the spatial-resolution and photon-statistics needs of each measurement, the workflow incorporated independently configurable spatial and temporal binning, while preserving total photon counts across binned regions. Temporal binning sums consecutive detection-time bins (time-correlated single photon counting, TCSPC, bins), computing rebinned temporal coordinates as the mean of the contributing time-bin centers. For spatial binning, the analysis notebook applies overlapping, moving-neighborhood photon summation, equivalent to a two-dimensional moving-box sum across each temporal bin, using a square neighborhood centered at each pixel with a step size of one pixel.

Unlike conventional non-overlapping binning, shifting this pixel neighborhood across every original pixel preserves native image dimensions and spatial sampling intervals, while pooling photons from neighboring pixels within a user-defined spatial radius independently for each time-bin. Each resulting spatially pooled fluorescence decay histogram is then utilized for either exponential fluorescence decay fitting or model-independent mean photon nanotime estimation.

Summing raw photon histograms prior to fluorescence lifetime estimation, rather than averaging precomputed pixel-wise fluorescence lifetimes, is especially advantageous in photon-limited measurements. Under a shared temporal gate and time reference, the mean photon nanotime of a spatially pooled decay equals the photon-count-weighted mean of the contributing pixels' mean nanotimes. This approach enables the more effective utilization of the available photon statistics, particularly under photon-limited acquisition conditions. However, because overlapping spatial summation pools signals across adjacent locations, it reduces effective spatial resolution, introduces spatial smoothing, and induces statistical correlations between neighboring pixel estimates. A spatial binning radius of 1 pixel (*i.e.*, an overlapping 3 x 3 pixel neighborhood) was therefore selected to balance these tradeoffs, yielding a theoretical ninefold increase in photon counts and a threefold improvement in shot-noise-limited signal-to-noise ratio under spatially homogeneous conditions while limiting loss of spatial specificity and improving the statistical precision of fluorescence lifetime-derived parameters.

Pixel-wise photon nanotime distributions (fluorescence decays), which were independently gated within each excitation laser's nanotime window across the respective photon stream/detection channels were analyzed using the following two approaches.

##### ***Model fitting-dependent fluorescence lifetime estimation:***

In TCSPC, a photon’s nanotime is its detection time relative to the preceding excitation pulse. Accumulating nanotimes into a histogram yields a fluorescence decay curve, which can be fitted using weighted nonlinear least squares model-fitting (NLSF) to estimate the mean fluorescence lifetime from the underlying fluorescence lifetime components.

Fluorescence decay histograms were analyzed using single-, bi-, or tri-exponential decay models incorporating a constant background contribution (eq. S1).

$$I(t) = \sum_{i=1}^{n} A_i \, e^{-\frac{t-t_0}{\tau_i}} + B \quad \text{(eq. S1)}$$

where $A_i$ and $\tau_i$ represent the amplitude and fluorescence lifetime of the *i*-th decay component, respectively, $B$ denotes the background contribution, and $t_0$ defines the temporal reference of the fitted decay. Fluorescence decay parameters were estimated by weighted NLSF optimization using iteratively updated fitted-photon-count-based statistical weights.

Decay model-fitting was performed over a user-defined temporal window (enabling selective analysis of fluorescence from each excitation pulse) extending from temporal reference nanotime into the decay tail, in a tail-fitting manner, hence without the explicit reconvolution of the instrument response function (IRF). The narrow IRF widths (full width half maximum, FWHM) relative to the slow fluorescence decay kinetics of the fluorophores we use, support tail fitting. The time-bin of the peak of a decay was either found automatically as the detection time-bin with the highest photon count within the chosen temporal window or set manually by the user. Rather than treating the peak as the decay model's time origin, a manually defined lower temporal boundary (corresponding to the onset of the fluorescence decay tail) also referred to as temporal reference, $t_0$, is used. We fixed $t_0$ to the time representing the first time-bin of the fitting window, which represents the start of the fitted decay rather than the physical excitation instant (so $t_0 = t_{peak}$ when fitting begins at the peak). This is mathematically allowed, since the mean of an exponentially distributed parameter equals the reciprocal of its exponent, the underlying lifetime, no matter what is the initial time from which the mean is calculated. In addition, a temporally constant, non-negative additive background term, $B$, was included in the model and co-optimized with the decay amplitudes and lifetimes during weighted NLSF.

Two definitions of mean fluorescence lifetimes are commonly used: (i) amplitude-weighted mean fluorescence lifetime, $\langle\tau\rangle_{amp}$, and (ii) intensity weighted mean fluorescence lifetime, $\langle\tau\rangle_{int}$. After fitting the fluorescence decay to a sum-of-exponentials, both metrics are calculated from the same underlying decay components, lifetimes and amplitudes, using different weighting schemes (eqs. S2, S3).

$$\langle\tau\rangle_{amp} = \frac{\sum_i A_i \tau_i}{\sum_i A_i} \quad \text{(eq. S2)}$$

and,

$$\langle\tau\rangle_{int} = \frac{\sum_i A_i \tau_i^2}{\sum_i A_i \tau_i} \quad \text{(eq. S3)}$$

The distinction between $\langle\tau\rangle_{amp}$ and $\langle\tau\rangle_{int}$ reflects how the individual decay components are weighted. The amplitude-weighted lifetime $\langle\tau\rangle_{amp}$ reflects the initial population fractions at time zero, with each component weighted in proportion to the number of excited fluorophores in that state immediately after excitation. It is also equivalent to the area under the decay curve. By contrast, the intensity-weighted lifetime $\langle\tau\rangle_{int}$ corresponds to the mean photon nanotime. Since longer-living species exhibit more fluorescence photons on average per excitation cycle, they contribute disproportionately more to the steady-state intensity than to the initial population fraction.

Intensity-weighted mean fluorescence lifetimes were used to reconstruct quantitative fluorescence lifetime images. All fitted outputs including individual lifetimes components and their associated amplitudes, fractional amplitudes, fractional integrated intensities, and goodness-of-fit metrics were retained. The quality of the fitted fluorescence decays was assessed via residual distributions and reduced chi-square statistics.

##### ***Model-independent mean photon nanotime estimation***:

To complement model-fitting-based mean fluorescence lifetimes, we analyzed the detected photon nanotime distribution using a fitting-free approach based on its algebraic mean. This model-independent estimation provides a computationally efficient alternative to iterative decay model-fitting.

The mean photon nanotime approach does not require explicit decomposition of the experimentally acquired fluorescence decay into individual exponential components. The mean photon nanotime was calculated directly from the detected photon nanotime distribution through a non-iterative weighted summation and averaging procedure. Because this closed-form calculation avoids iterative optimization, it offers low computational overhead and high throughput. This advantage is especially pronounced under low-photon conditions, where low per-pixel or per-decay counts lead to strong Poisson shot noise. Under conditions of sparse photon statistics, multi-component curve fitting becomes an ill-conditioned nonlinear inverse problem, in which small count fluctuations generate high variance in estimated fluorescence lifetimes and fractional amplitudes, rendering reliable parameter estimation impractical.

The temporal reference, $t_0$, establishes a consistent temporal reference between model-dependent fluorescence decay model-fitting and model-independent algebraic mean analysis without explicit IRF reconvolution. This temporal reference nanotime, $t_0$, was set as the initial time relative to which the mean photon nanotime is estimated. Because decay-tail analysis starts at the decay peak or slightly after it, this method is preferred rather than modeling the rising edge or IRF, thus anchoring both calculations to $t_0$ aligns their time axes. This temporal reference was subtracted from the measured photon nanotimes (as in eq. S4) prior to calculating the mean photon nanotime over a user-defined temporal window (enabling selective analysis of fluorescence photons from each excitation pulse). This transformation is mathematically equivalent to computing the algebraic mean of the detected photon nanotimes in distribution peak-referenced temporal coordinates, preserving the measured histogram while aligning the initial time-point with that of fluorescence decay fitting without assuming a decay model.

To account for background contributions, an independently estimated, temporally uniform background was subtracted during analysis. Background photon count density was either specified manually or estimated directly from a user-defined spatial background region of interest (ROI) and temporal interval, separate from the fluorescence signal under study.

For a discretized photon nanotime histogram containing a temporally uniform background, the background-corrected mean photon nanotime is given by (eq. S4).

$$\langle t\rangle_G = \frac{\sum_{j\in G}(t_j - t_0)(n_j - B)}{\sum_{j\in G}(n_j - B)} \quad \text{(eq. S4)}$$

where $n_j$ is the experimentally detected photon count in the $j$-th TCSPC time-bin, and $B$ is the average photon count of background photons per temporal bin, $t_j$ is the photon nanotime associated with $j$-th TCSPC time-bin, $t_0$ is the selected reference nanotime, and $G$ represents the number of TCSPC time-bins selected for the analysis. The nanotime acquisition window $T$ is divided into $M$ equally-spaced TCSPC time-bins with width $\Delta t$.

For background-corrected multi-exponential fluorescence decay the resulting mean photon nanotime, $\langle t \rangle_G$, should correspond to the intensity-weighted mean fluorescence lifetime, $\langle \tau \rangle_{int}$ (see eq. S3).

Notably, eq. S4 can be reorganized into a transformation that provides the background-corrected mean photon nanotime from the uncorrected mean photon nanotime (eq. S5).

$$\langle t \rangle_G = \frac{\langle t \rangle_{G,uncorrected} - N_{BG} \frac{TG(G+1)}{2M^2 N_{Photons}}}{1 - N_{BG} \frac{(G+1)}{M N_{Photons}}} \quad \text{(eq. S5)}$$

where the nanotime acquisition window $T$ is divided into $M$ equally spaced temporal bins with width $\Delta t$, $G$, as defined above, represents the number of TCSPC time- bins selected for the analysis, relative to the $0^{th}$ time-bin, which is the first time-bin in the analyses at the maximum of the underlying fluorescence decay, $N_{BG}$ is the total estimated background photon count across the complete $M$-bin acquisition, $N_{Photons}$ is the total detected photon count within the selected range of TCSPC time-bins and $\langle t \rangle_{G,uncorrected}$ is the the background-uncorrected mean photon nanotime.

The uncorrected mean photon nanotime can be calculated accordingly (eq. S6).

$$\langle t \rangle_{G,uncorrected} = \frac{\sum_{j \in G} t_j n_j}{\sum_{j \in G} n_j} - t_0 \quad \text{(eq. S6)}$$

For data reliability, measurements containing insufficient net fluorescence photons following background correction were excluded from subsequent quantitative analysis.

The Experimental determination of background contributions to mean photon nanotime is discussed in detail in Appendix 4

##### ***Background estimation***:

Although the temporally invariant background contribution within TCSPC time-bins can, in principle, be estimated either through fluorescence decay fitting ($B_{fit}$, see eq. S1) or independently from a representative spatial and temporal background region ($B_{ROI}$), the two approaches are not necessarily equivalent. Background estimation through fluorescence decay fitting is dependent on the assumed decay model and may be influenced by correlations between the background and long-living fluorescence decay components and their representations in the optimized parameter values. In contrast, independent background estimation enables correction of the detected photon nanotime distribution without imposing a fluorescence decay model.

##### ***Quantitative FLIM image reconstruction and data export***:

Both model-dependent and model-independent analyses were applied pixel-by-pixel within user-defined ROIs to generate spatial maps of intensity-weighted mean fluorescence lifetimes and mean photon nanotimes, respectively. More generally, any measured observable such as fluorescence intensity or fitted parameter can be spatially mapped as image contrast.

Calculated results were exported as image matrices (ASCII), pixel-wise CSV tables, and compressed NumPy archives, accompanied by corresponding image files and analysis metadata.

#### ***Code 3: Image matrix algebra***

Code 3 is for pixel/element-wise algebraic transformations (addition, subtraction, multiplication, and division) across spatially aligned image parameter matrices. The workflow derives quantitative parameter images from two or three independently acquired/derived experimental matrices, such as fluorescence intensity, mean fluorescence lifetime, mean photon nanotime, and related fluorescence observables. Numerical matrices were imported as double-precision arrays from two required and one optional user-defined directories, assigned to the variables X, Y, and (when present) Z, respectively, with support for whitespace-delimited .TXT and .DAT files, as well as comma-delimited .CSV files. For batch processing, matching matrices were paired via configurable filename rules, whereas single pairs could be selected regardless of filename. All input matrices were required to share identical spatial dimensions so that corresponding entries will be mapped into the same spatial positions. To turn a mathematical description/formula typed by the user (such as (X - Y) / Z) into fast image calculations, the code first parses the text/formula into a structured/hierarchical tree using Python's built-in Abstract Syntax Tree (AST) tool. This tree shows which parts of the formula are variables (X, Y, Z), which are numbers, and which are math operations (+, -, *, /), while keeping parentheses and the order of operations intact. Next, the parsed expressions were subsequently translated into corresponding vectorized NumPy array operations, *i.e.*, the code converts that tree into NumPy array operations, so math is performed across the entire image at once, rather than looping pixel-by-pixel. For each spatial position ($i,j$), the resulting parameter value, $R_{ij}$, was calculated (eq. S7).

$$R_{ij} = f\left(X_{ij}Y_{ij}Z_{ij}\right) \quad \text{(eq. S7)}$$

This generalized framework enables flexible combinations of experimentally derived parameter matrices and numerical coefficients to produce quantitative parameter maps independently at each pixel, preserving the dimensionality and spatial arrangement of the input matrices.

Missing entries are represented as *NaN* (Not a Number). During each operation, the code checks the numerical validity of both the operands and the resulting values, assigning *NaN* to nonfinite inputs as well as undefined intermediate or final results, while retaining valid zero and negative values unchanged. Invalid pixels are neither removed nor interpolated, preserving the spatial layout of the original image.

The resulting quantitative parameter matrices were exported as tab-separated ASCII files for image visualization, statistical analysis, and downstream quantitative processing.

The herein provided Jupyter notebook (DOI:10.5281/zenodo.25604331) is particularly well-suited for generating fluorescence lifetime delay, apparent FRET efficiency, and non-FRET donor molar fraction images, and matrices corrected for spectral crosstalk, among other quantitative observables.

#### ***Code 4: interactive matrix visualization module***

##### ***Quantitative visualization of FLIM and FRET parameter matrices***:

Code 4 is for the interactive visualization and spatial calibration of two-dimensional numerical image matrices using NumPy, Matplotlib, and ipywidgets within a Jupyter notebook. In FLIM-FRET analysis, these matrices can represent the fluorescence intensity, mean fluorescence lifetime, mean photon nanotime, apparent FRET efficiency, non-FRET donor molar fraction, or other experimentally derived parameters. Numerical matrices were imported from delimited text files, cast to two-dimensional floating-point arrays, and indexed by unique dataset identifiers. Nonfinite entries were flagged via Boolean masking and excluded from descriptive statistics, while retaining their spatial coordinates and rendering them in a dedicated color. Quantitative pseudocolor images were generated by linearly mapping finite pixel values onto a display range that could be set manually or determined automatically from finite entries in the displayed region. Independent controls provided per-image adjustments for color limits, palettes, missing-pixel display, and spatial ROIs, while nearest-neighbor interpolation prevented artificial smoothing between adjacent pixels. For visualization and descriptive statistics, finite entries were identified via a Boolean validity mask, with valid zero and negative values retained. Nonfinite (*NaN* and infinite) values were masked during rendering and assigned a selectable color, black by default, without altering or deleting entries in the underlying numerical matrix, whereas finite values outside the display limits defaulted to the colormap's extreme colors. Physical spatial calibration was introduced via a user-defined pixel-to-μm scale factor. Rectangular ROIs can be selected using discrete matrix indices or calibrated physical coordinates, while preserving the original coordinate reference. All visualization, contrast scaling, and coordinate transformations operated non-destructively without altering the underlying numerical parameter matrices, and calibrated figures were exported in raster or vector formats for analysis, comparison, and presentation.

#### ***Code 5: interactive intensity-weighted matrix visualization module***

##### ***Weighted statistical analysis of FLIM and FRET parameter distributions***:

Code 5 is a generalized Python framework that was implemented for weighted and unweighted statistical analysis of spatially aligned parameter matrices. Two numerical matrices, *A* and *B*, representing a weighting factor and a parameter of interest, respectively, were loaded as two-dimensional floating-point NumPy arrays. For weighted analysis, pixels with nonfinite entries in $B$ or nonfinite/negative weights in $A$ were excluded. Conventional/unweighted histograms were constructed by counting the number of eligible pixels within discrete intervals of $B$. Weighted histograms were generated by accumulating the corresponding $A$ values of pixels assigned to each interval of $B$. Consequently, $B$ determined the histogram bin assignment, whereas $A$ determined the contribution of each pixel to the corresponding bin.

Each histogram was normalized independently by its total within the selected binning range to yield relative percentage distributions. Probability-density distributions were additionally obtained by normalizing these fractions by their corresponding bin widths. The arithmetic and weighted mean values of $B$ were directly calculated from the eligible pixel populations, with the weighted mean (eq. S8).

$$\langle B \rangle_A = \frac{\sum_p A_p B_p}{\sum_p A_p} \quad \text{(eq. S8)}$$

This framework enabled direct comparison between the spatial pixel distribution of an experimentally derived parameter, such as the mean fluorescence lifetime and its corresponding distribution weighted by an independent observable, such as the fluorescence intensity in the same fluorescence detection channel.

##### ***Multidimensional visualization through weighting factor-dependent brightness modulation***:

A dual-parameter visualization strategy encoded two spatially aligned FLIM-FRET observables within a single pseudocolor image. Values of parameter $B$ were linearly normalized across a specified range and mapped to RGB vectors via a selected colormap, whereas the corresponding values of parameter $A$ were independently normalized and passed through a configurable power-law transformation to yield pixel-specific brightness multipliers. Multiplying each RGB vector by its corresponding brightness factor preserved the relative channel proportions set by $B$, while scaling brightness according to $A$. Original and brightness-modulated images shared an identical color scale for $B$, accompanied by a separate grayscale key for $A$, enabling the simultaneous visualization of both observables without altering the underlying numerical arrays.

##### ***Weighting factors (WF):***

Image types and their WF are as noted in the table below

| Image type | WF |
| --- | --- |
| $\tau$ | $I$ |
| $\Delta\tau_{A_{em.}}$ | $I_{D_{ex.}D_{em.}} * (1 - x_{nonFRET}) + I_{D_{ex.}A_{em.}}$ |
| $E_{app.}$ | $I_{D_{ex.}D_{em.}} * (1 - x_{nonFRET}) + I_{D_{ex.}A_{em.}}$ |
| $x_{nonFRET}$ | $I_{D_{ex.}D_{em.}} * x_{nonFRET}$ |

### Supplemental Appendices

#### *Appendix 1: FRET-associated delay in acceptor mean fluorescence lifetime*

Following donor excitation, the temporal evolution of the donor (*D*) and acceptor (*A*) excited-state populations, $D^*(t)$ and $A^*(t)$, are governed by coupled first-order kinetic rate equations, respectively. In this regime, the *A* excited-state population is continuously populated by *D*-to-*A* excitation energy transfer, while depopulated through its intrinsic radiative and nonradiative pathways. Unlike direct *A* excitation, FRET-sensitized *A* excitation is temporally distributed according to the *D*-to-*A* energy transfer kinetics (eqs. S9, S10).

$$\frac{dD^*(t)}{dt} = -\frac{D^*(t)}{\tau_{D_{ex.}D_{em.},FRET}} \quad \text{(eq. S9)}$$

$$\frac{dA^*(t)}{dt} = k_{FRET}D^*(t) - \frac{A^*(t)}{\tau_{A_{ex.}A_{em.}}} \quad \text{(eq. S10)}$$

where $\tau_{D_{ex.}D_{em.},FRET} = (k_D + k_{FRET})^{-1}$ and $\tau_{A_{ex.}A_{em.}} = {k_A}^{-1}$ represent the *D* excited-state lifetime in the presence of *A* due to FRET and the intrinsic *A* lifetime and depend on the rates of the *D* and *A* de-excitation processes, respectively.

The population kinetics of the *D* and *A* excited-state can therefore be derived, using the initial conditions, $D^*(0) = 1$ and $A^*(0) = 0$ (eqs. S11, S12).

$$D^*(t) = e^{-\frac{t}{\tau_{D_{ex.}D_{em.},FRET}}} \quad \text{(eq. S11)}$$

$$A^*(t) = k_{FRET} \int_0^t e^{-\frac{u}{\tau_{D_{ex.}D_{em.},FRET}}} e^{-\frac{t-u}{\tau_{A_{ex.}A_{em.}}}} du \quad \text{(eq. S12)}$$

The integral accounts for all possible *D* excited-state residence times *u* before energy transfer, followed by *A* excited-state residence time *t-u* post energy transfer.

Since FRET-sensitized *A* fluorescence is proportional to $A^*(t)$, the normalized photon detection time distribution can be expressed as the convolution of the corresponding normalized *D* and *A* excited-state residence-time distributions (eq. S13).

$$p_{D_{ex.}A_{em.}}(t) = p_{D_{ex.}D_{em.},FRET}(t) * p_{A_{ex.}A_{em.}}(t) = \int_0^t \frac{e^{-\frac{u}{\tau_{D_{ex.}D_{em.},FRET}}}}{\tau_{D_{ex.}D_{em.},FRET}} \frac{e^{-\frac{t-u}{\tau_{A_{ex.}A_{em.}}}}}{\tau_{A_{ex.}A_{em.}}} du \quad \text{(eq. S13)}$$

where $*$ denotes the convolution operator and $p_{D_{ex.}A_{em.}}(t)$ is the *D* excited-state residence time distribution conditional on successful FRET.

By virtue of the first-moment additivity theorem of convolution, for normalized excited-state residence-time distributions with finite first moments under an independent sequential transfer model, the mean photon detection time of FRET-sensitized *A* photons equals the sum of the corresponding mean *D* and *A* residence times (eqs. S14, S15).

$$\tau_{D_{ex.}A_{em.}} = \int_0^\infty t\, p_{D_{ex.}A_{em.}}(t)\, dt = \int_0^\infty t\, p_{D_{ex.}D_{em.},FRET}(t)\, dt + \int_0^\infty t\, p_{A_{ex.}A_{em.}}(t)\, dt \quad \text{(eq. S14)}$$

$$\tau_{D_{ex.}A_{em.}} = \tau_{D_{ex.}D_{em.},FRET} + \tau_{A_{ex.}A_{em.}} \quad \text{(eq. S15)}$$

#### ***Appendix 2: Influence of donor leakage and direct acceptor excitation crosstalk factors on the mean fluorescence intensity-based FRET Imaging***

The FRET ratio reports the redistribution of fluorescence from *D*-to-*A* upon *D* excitation. Increased FRET efficiencies suppress *D* fluorescence and enhance FRET-sensitized *A* fluorescence. The FRET ratio is easily obtainable in fluorescence microscopy with a single excitation source (for *D* excitation) and recording fluorescence in two spectrally split detection channels (eq. S16).

$$FRET_{ratio} = \frac{I_{D_{ex.}A_{em.}}}{I_{D_{ex.}D_{em.}}} = \frac{\eta_A \cdot \Phi_A}{\eta_D \cdot \Phi_{D,DO}} \cdot \frac{E}{1-E} = \frac{\eta_A \cdot k_{R,A}}{\eta_D \cdot k_{R,D}} \cdot \frac{\tau_{A_{ex.}A_{em.}}}{\tau_{D_{ex.}D_{em.},DO}} \cdot \frac{E}{1-E} \quad \text{(eq. S16)}$$

where $\eta_D$ and $\eta_A$ are the *D* and *A* detection efficiencies at their respective spectral detection ranges, $\Phi_{D,DO}$ and $\Phi_A$ are their corresponding fluorescence quantum yields, $k_{R,D}$ and $k_{R,A}$ are the *D* and *A* radiative decay rates, $\tau_{A_{ex.}A_{em.}}$ is the mean fluorescence lifetime of *A* after being directly excited, and $\tau_{D_{ex.}D_{em.},DO}$ is the mean fluorescence lifetime of *D* in the absence of FRET. Ratiometric FRET imaging remains particularly useful when the objective is to detect FRET or compare relative changes across conditions.

Now, let us consider a heterogeneous population of *D*-tagged molecules, with a molar fraction $x_{nonFRET}$ of *D*-tagged molecules not engaged in FRET, whereas the remaining fraction (*i.e.*, 1-$x_{nonFRET}$) engage in FRET with an underlying mean *E* (eq. S17).

$$FRET_{ratio} = \frac{\eta_A \cdot \Phi_A}{\eta_D \cdot \Phi_{D,DO}} \cdot \frac{(1-x_{nonFRET})E}{1-(1-x_{nonFRET}) \cdot E} = \frac{\eta_A \cdot k_{R,A}}{\eta_D \cdot k_{R,D}} \cdot \frac{\tau_{A_{ex.}A_{em.}}}{\tau_{D_{ex.}D_{em.},DO}} \cdot \frac{(1-x_{nonFRET})E}{1-(1-x_{nonFRET}) \cdot E} \quad \text{(eq. S17)}$$

Notably, the dependence of *E* shown in eq. S16 holds true, as long as the *A* fluorescence signal is free from background and spectral crosstalk, *i.e.* *Lk* and *Dir*. Without correction, the *Lk* and *Dir* coefficients change the experimentally measured FRET-sensitized *A* fluorescence following *D* excitation, $I_{D_{ex.}A_{em.}}$, which alters/inflates the intensity-based $FRET_{ratio}$ parameter above what is expected due solely to FRET. When the correction coefficients *Lk* and *Dir* applied, the corrected $FRET_{ratio}$ changes accordingly (eq. S18).

$$FRET_{ratio}^{corr} = \frac{I_{D_{ex.}A_{em.}} - Lk \cdot I_{D_{ex.}D_{em.}} - Dir \cdot I_{A_{ex.}A_{em.}}}{I_{D_{ex.}D_{em.}}} = \frac{I_{D_{ex.}A_{em.}}}{I_{D_{ex.}D_{em.}}} - Lk - Dir \cdot \frac{I_{A_{ex.}A_{em.}}}{I_{D_{ex.}D_{em.}}} = FRET_{ratio} - Lk - Dir \cdot \frac{I_{A_{ex.}A_{em.}}}{I_{D_{ex.}D_{em.}}} \quad \text{(eq. S18)}$$

The two correction coefficients are calculated from single label *D*-only and *A*-only controls (eqs. S19, S20).

$$Lk = \left(\frac{I_{D_{ex.}A_{em.}}}{I_{D_{ex.}D_{em.}}}\right)_{DO} \quad \text{(eq. S19)}$$

$$Dir = \left(\frac{I_{D_{ex.}A_{em.}}}{I_{A_{ex.}A_{em.}}}\right)_{AO} \quad \text{(eq. S20)}$$

A FRET-negative control containing both fluorophores, such as a binding-deficient mutant with comparable subcellular localizations, establishes the baseline FRET ratio value expected in the absence of specific association. This baseline includes contributions from spectral crosstalk (*Lk* and *Dir*) and may also include nonspecific FRET at high local fluorophore densities. A FRET-positive control, such as a linked *D-A* pair with independently characterized *E* values, provides a reference for a FRET-active state.

#### ***Appendix 3: The influence of crosstalk on mean fluorescence lifetime-based FRET imaging***

Our analytical framework works best when the *PIE* hardware - pulsed-laser wavelengths, emission dichroics, and bandpass filters match the chosen *D-A* pair to minimize donor spectral leakage to the acceptor detection channel (*Lk*) and direct acceptor excitation with the excitation source intended primarily for donor excitation (*Dir*).

Table S1 summarizes representative *D-A* pairs and compatible pulsed-laser lines drawn from widely used FRET systems. Classic pairs such as eCFP–eYFP illustrate why hardware selection matters: extensive spectral overlap makes isolating a leakage-free detection window difficult, resulting in substantial *Lk*. In practice, however, emission filters are usually easier to swap than preinstalled picosecond pulsed lasers, so collecting red-shifted *A* photons with tailored bandpass filters and treating negligible *Lk* as a pragmatic working assumption is often realistic.

By contrast, assuming negligible *Dir* does not always hold under a fixed set of excitation lines, especially when *Dir* is nonnegligible (eq. S21).

$$\tau_{D_{ex.}A_{em.}} = \tau_{A_{ex.}A_{em.}} + (1 - Dir)\tau_{D_{ex.}D_{em.},FRET} \quad \text{(eq. S21)}$$

Eq. S20 introduces the fraction of *A*-channel fluorescence after *D* excitation that originates from direct *A* excitation (governed by *A* absorption at the *D*-excitation wavelength, and the relative brightness/abundance of directly excited versus FRET-sensitized *A*s).

Given this fraction, the target mean fluorescence lifetime can still be recovered (eq. S22).

$$\tau_{D_{ex.}D_{em.},FRET} = \frac{\tau_{D_{ex.}A_{em.}} - \tau_{A_{ex.}A_{em.}}}{1 - Dir} = \frac{\Delta\tau_{A_{em.}}}{1 - Dir} \quad \text{(eq. S22)}$$

As well as the crosstalk corrected FRET-associated *D* mean fluorescence lifetime (eq. S23).

$$\tau_{D_{ex.}D_{em.},FRET} = \frac{\tau_{D_{ex.}A_{em.}} - Lk \cdot \tau_{D_{ex.}D_{em.}} - (1 - Lk) \cdot \tau_{A_{ex.}A_{em.}}}{1 - Lk - Dir} \quad \text{(eq. S23)}$$

In intermolecular FRET, where *D:A* stoichiometry and FRET engagement vary between pixels, static spectral estimates of *Dir* are often inadequate. Instead, pixel-wise crosstalk correction using PIE intensities and single-reference calibration factors from *D*- and *A*-only controls account for stoichiometry-driven shifts, including higher *Dir* when excess *A*-only is present. This relaxes the negligible crosstalk assumptions at the price of additional control measurements and propagated calibration uncertainty. Taken together, these considerations underscore why selecting *D-A* pairs that inherently suppress both *Lk* and *Dir* remains advantageous.

#### ***Appendix 4: Experimental determination of background contributions to mean photon nanotime***

Background correction of mean photon nanotimes in fluorescence lifetime imaging microscopy (FLIM) and single-molecule fluorescence burst (smfBurst) analysis follows a common mathematical framework, although the experimental determination and computational implementation of the background photon contribution differs between the two methodologies. In both cases, the correction involves independent estimation of the expected number of background photons and their mean photon nanotime, followed by subtraction of their respective contributions to the $0^{th}$ and $1^{st}$ temporal moments of the experimentally measured photon nanotime distribution.

For a discretized photon nanotime histogram containing a temporally uniform background (which is the case for background photon nanotimes in TCSPC), the background-corrected mean photon nanotime is given by eq. S4.

The photon nanotime total acquisition window $T$ (the TAC window in TCSPC) is divided into $M$ equally-spaced time-bins (the maximal number of TCSPC time-bins) with width $\Delta t$ (the TCSPC time resolution).

By separately expressing the $0^{th}$ and $1^{st}$ temporal moments of the measured photon-counts and background photon-count distributions, eq. S4 can be reformulated (eq. S24).

$$\langle t \rangle_G = \frac{\sum_{j \in G}(t_j - t_0)n_j - \sum_{j \in G}(t_j - t_0)B}{\sum_{j \in G} n_j - \sum_{j \in G} B} = \frac{N_{Photons}\langle t \rangle_{G,uncorrected} - B\sum_{j \in G}(t_j - t_0)}{N_{Photons} - B(G+1)} = \frac{N_{Photons}\langle t \rangle_{G,uncorrected} - B\frac{TG(G+1)}{2M}}{N_{Photons} - B(G+1)} \quad \text{(eq. S24)}$$

where $n_j$ is the experimentally detected photon count in the $j$-th TCSPC time-bin, out of a range, G, of selected time-bins, $B$ is the average photon count of background photons per time-bin, $t_j$ is the photon nanotime associated with $j$-th time-bin, and $t_0$ is the selected reference nanotime. The nanotime acquisition window $T$ is divided into $M$ equally-spaced TCSPC time-bins with width $\Delta t$. $G$ is the number of time-bins selected for the analysis, relative to the $0^{th}$ time-bin, which is the first time-bin in the analyses at the maximum of the underlying fluorescence decay, $N_{Photons}$ is the total detected photon count within the selected range of time-bins and $\langle t \rangle_{G,uncorrected}$ is the the background-uncorrected mean photon nanotime (calculated as in eq. S6).

$N_{BG}$ is the total estimated background photon count across the complete $M$ time-bins (eq. S25).

$$B = \frac{N_{BG}}{M} \quad \text{(eq. S25)}$$

Thus, eq. S5 can be derived as is shown below (eq. S26).

$$\langle t \rangle_G = \frac{N_{Photons}\langle t \rangle_{G,uncorrected} - N_{BG}\frac{TG(G+1)}{2M^2}}{N_{Photons} - N_{BG}\frac{(G+1)}{M}} = \frac{\langle t \rangle_{G,uncorrected} - N_{BG}\frac{TG(G+1)}{2M^2 N_{Photons}}}{1 - N_{BG}\frac{(G+1)}{M N_{Photons}}} \quad \text{(eq. S26)}$$

Assuming a temporally uniform background (which is the case for background photons in TCSPC) and exploiting the linearity of summation, bin-wise background correction can be reformulated as an integrated temporal-moment correction (eqs. S4 and S5) by subtracting the expected $0^{th}$- and $1^{st}$-order background moments directly from their measured counterparts. Mathematically equivalent to direct bin-wise subtraction, this moment-level formulation avoids explicit bin-wise background subtraction and the associated handling or truncation of negative background-subtracted photon counts.

This provides a unified mathematical framework for both histogram-based FLIM analysis and photon-by-photon single-molecule/particle/cell fluorescence burst analysis.

##### ***Estimation of background contributions in FLIM analysis***:

In pixel-wise FLIM analysis, background photon counts were independently determined from a user-selected representative spatial background region of interest (ROI) within the corresponding nanotime acquisition window. The total number of photons detected within the background ROI can therefore be estimated (eq. S27).

$$C_{BG} = \sum_{p=1}^{L_{BG}} \sum_{i=1}^{M_{BG}} n_{p,i}^{BG} \quad \text{(eq. S27)}$$

where $L_{BG}$ is the number of spatial pixels within the background ROI, $M_{BG}$ is the number of TCSPC time-bins within the selected background nanotime window, and $n_{p,i}^{BG}$ is the photon count associated with spatial pixel $p$ and time-bin $j$.

Normalization by the number of contributing spatial pixels and the width of the selected window of nanotimes to be analyzed, yields the background photon count density per pixel per unit nanotime (eq. S28).

$$\rho_{BG} = \frac{C_{BG}}{L_{BG} M_{BG} \Delta t_{BG}} \quad \text{(eq. S28)}$$

where $\Delta t_{BG}$ is the width of the selected window of nanotimes to be analyzed.

This experimentally determined background count was subsequently scaled according to the number of pixels, $L$, contributing to each analyzed nanotime histogram and the duration of the complete nanotime acquisition window $T$, $M\Delta t$, to obtain the expected number of background photons (eq. S29).

$$N_{BG} = \rho_{BG} L M \Delta t \quad \text{(eq. S29)}$$

For the overlapping 3 x 3 spatial binning employed in this study, $L = 9$ for interior image pixels, with appropriate adjustment at the image boundaries.

Background estimation was performed using the same range of nanotime values as that employed for fluorescence decay analysis, comprising $G + 1$ TCSPC time-bins, and assuming identical time-bin widths, where $M_{BG} = G + 1$ and $\Delta t_{BG} = \Delta t$.

Therefore, the expected background photon count across the complete acquisition window can be expressed (eq. S30).

$$N_{BG} = C_{BG} \frac{L}{K_{BG}} \frac{M}{G+1} \quad \text{(eq. S30)}$$

The independently estimated values of $N_{BG}$ were subsequently employed in eq. S5 to calculate the background-corrected mean photon nanotime.

We have implemented this approach in our Python based computation workflow “NPZ analysis” (also referred as Code 2).

##### ***Estimation of background contributions in analysis of photon bursts***

In photon burst analysis, background rates can be estimated independently from the distribution of inter-photon absolute detection times, also known as macrotimes. The macrotime information, $T_j$, is used in identifying single-molecule/particle/cell photon bursts, estimate background photon detection rates, $k_{BG}$, based on inter-photon macrotime delays, $\Delta T_j$, over successive intervals of the measurement, and after identifying photon bursts with instantaneous rates higher than F times $k_{BG}$, calculate burst durations. Unlike FLIM analysis, where background estimation relies on spatial discrimination between signal and background regions, photon burst analysis uses the temporal separation of molecular fluorescence bursts from background-dominated photon detection.

The expected number of background photons contributing to an individual photon burst within the selected photon stream and nanotime acquisition window $G$, is determined from the multiplication of the background rate and the burst duration, $k_{BG} \cdot \Delta T_j$.

### Supplemental Figures

#### Supplemental Figure S1:

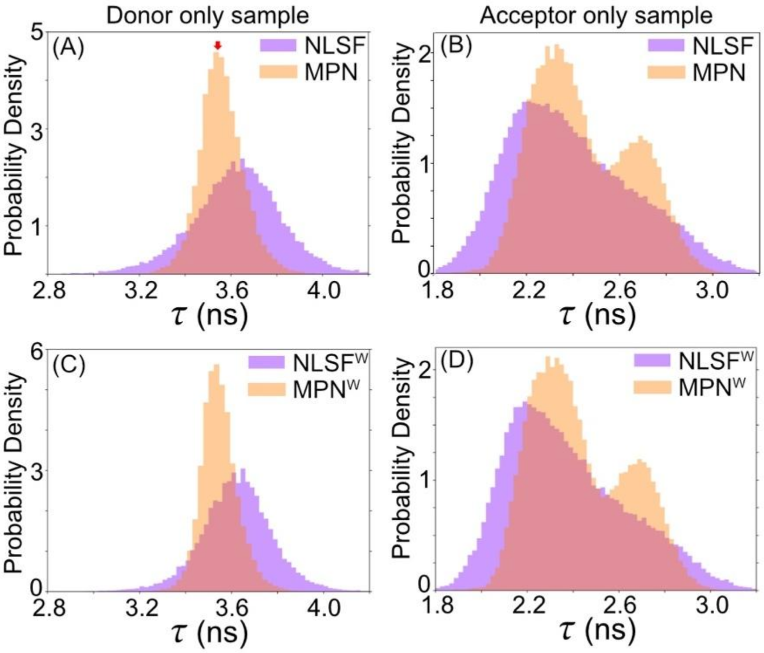


Figure S1. Comparison of mean fluorescence lifetime estimates from two different analytical approaches – model tail-fitting of fluorescence decays using an exponential decay model via iteratively-reweighted NLSF and mean photon nanotimes. Mean fluorescence lifetime distribution for (A) donor-only, (B) acceptor-only; intensity weighted mean fluorescence lifetime for (C) donor-only, (D) acceptor-only in SH-SY5Y cell samples (as shown in Fig. 2).

#### Supplemental Figure S2:

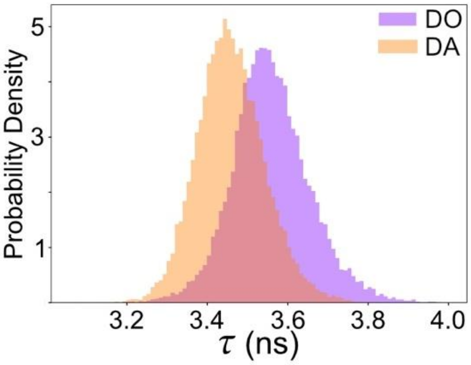


Figure S2. Comparison of pixel-wise donor mean photon nanotime distributions obtained for singly tagged donor-only (*D*O) and doubly tagged donor in the presence of acceptor (*DA*) SH-SY5Y cell samples (collected form image pixels shown in Figs. 2C,D, respectively).

**Supplemental Figure S3:**

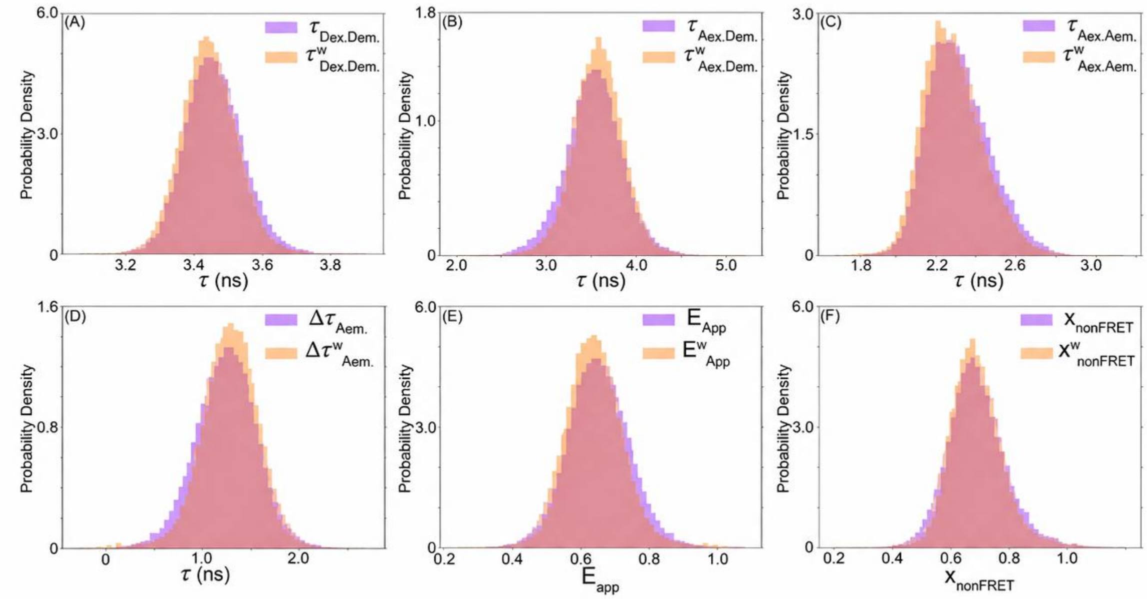


Figure S3. Comparison of intensity-weighted and unweighted pixel-wise parameter distributions for different measured fluorescence lifetime and derived FRET associated parameters.

### Supplemental Figure S4:

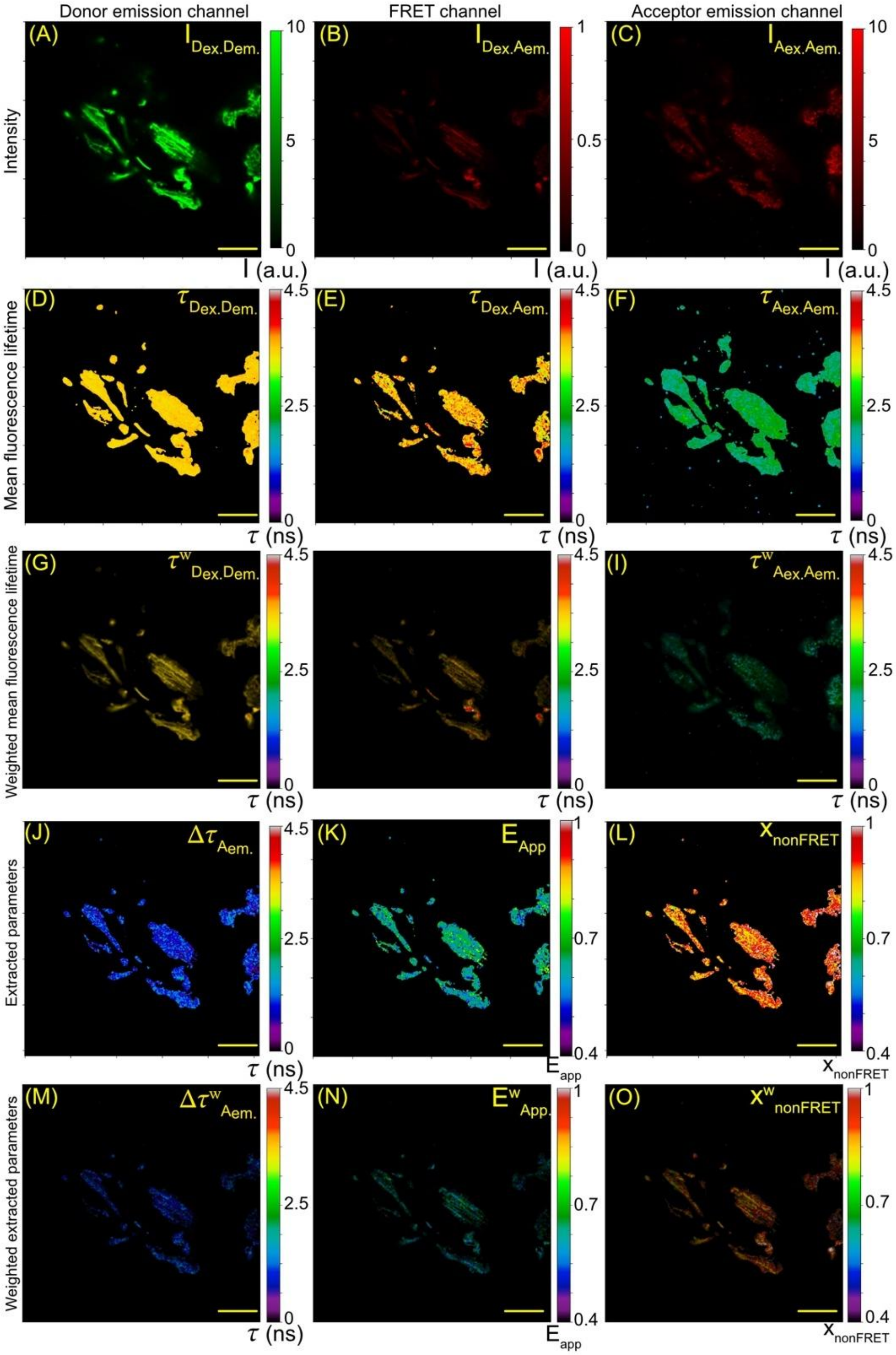


Figure S4. For cellular replicate #2, (A-C) Fluorescence intensity images of *donor fluorescence* following *donor* excitation (donor *emission* channel; A), *Acceptor fluorescence* following *donor* excitation and FRET-sensitization (FRET channel; B), and *acceptor fluorescence* following direct *acceptor* excitation *(Acceptor* emission channel; C), and the (D-F) corresponding mean photon nanotime images, and the (G-I) intensity-weighted mean photon nanotime images. (J-L) Images of the *acceptor* mean photon nanotime delay $\Delta\tau_{A_{em.}}$ (J), the apparent FRET efficiency $E_{App}$ (K), and the non-FRET molar fraction of *donor-tagged molecules*, $x_{nonFRET}$ (L), respectively, and (M-O) their respective intensity-weighted images. In the intensity-weighted images, hue encodes the underlying parameter, and brightness encodes the display weight. *Scale bars 10 µm; 60x60* $µm^2$*; 512x512 pixels; pixel dwell time 0.5 ms*.

### Supplemental Figure S5:

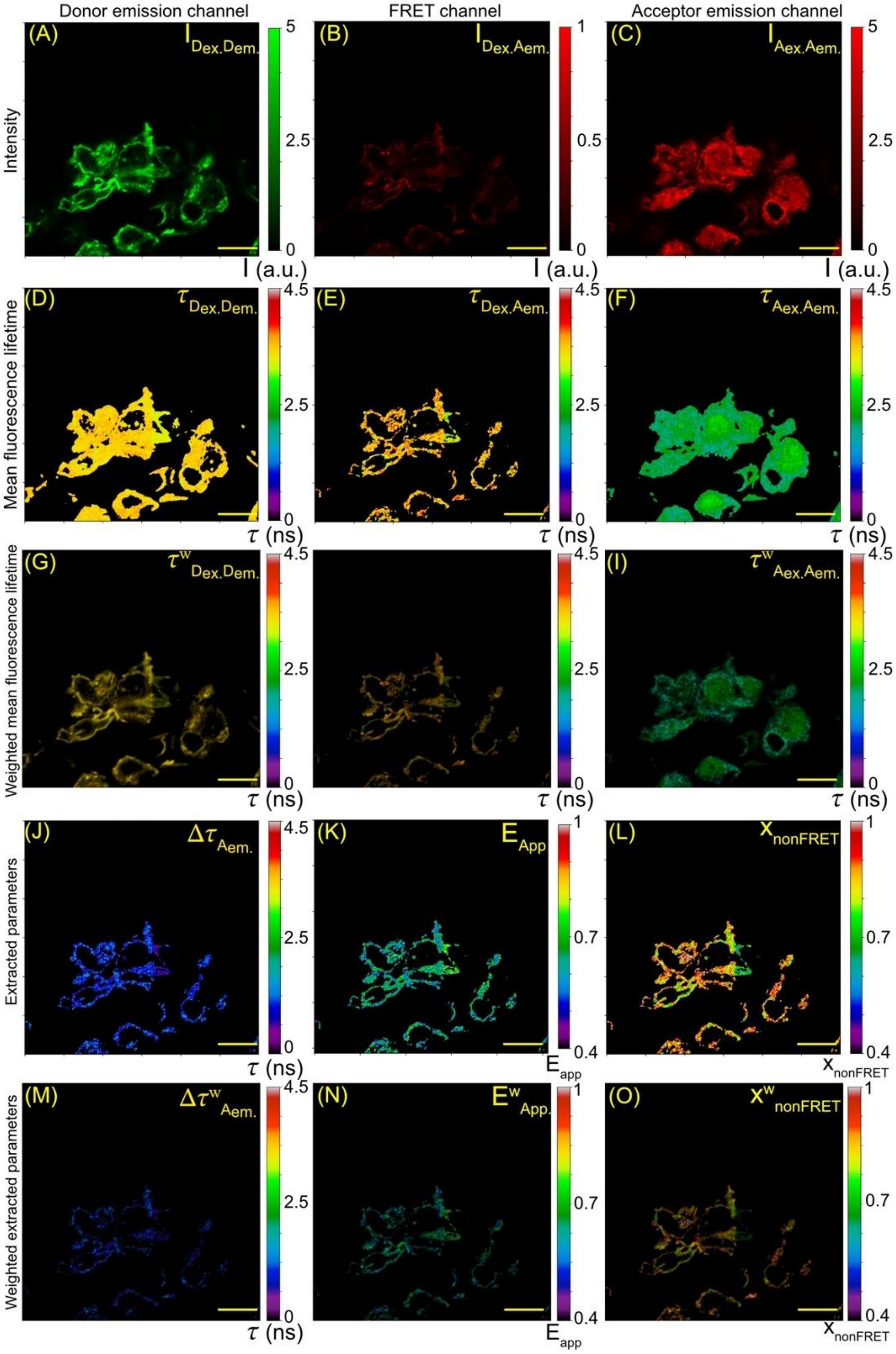


Figure S*5*. For cellular replicate *#3*, (A-C) Fluorescence intensity images of *donor fluorescence* following *donor* excitation (donor *emission* channel; A), *Acceptor fluorescence* following *donor* excitation and FRET-sensitization (FRET channel; B), and *acceptor fluorescence* following direct *acceptor* excitation *(Acceptor* emission channel; C), and the (D-F) corresponding mean photon nanotime images, and the (G-I) intensity-weighted mean photon nanotime images. (J-L) Images of the *acceptor* mean photon nanotime delay $\Delta\tau_{A_{em.}}$ (J), the apparent FRET efficiency $E_{App}$ (K), and the non-FRET molar fraction of *donor-tagged molecules*, $x_{nonFRET}$ (L), respectively, and (M-O) their respective intensity-weighted images. In the intensity-weighted images, hue encodes the underlying parameter, and brightness encodes the display weight. *Scale bars 10 µm; 60x60* $µm^2$*; 512x512 pixels; pixel dwell time 0.5 ms*.

### Supplemental Figure S6:

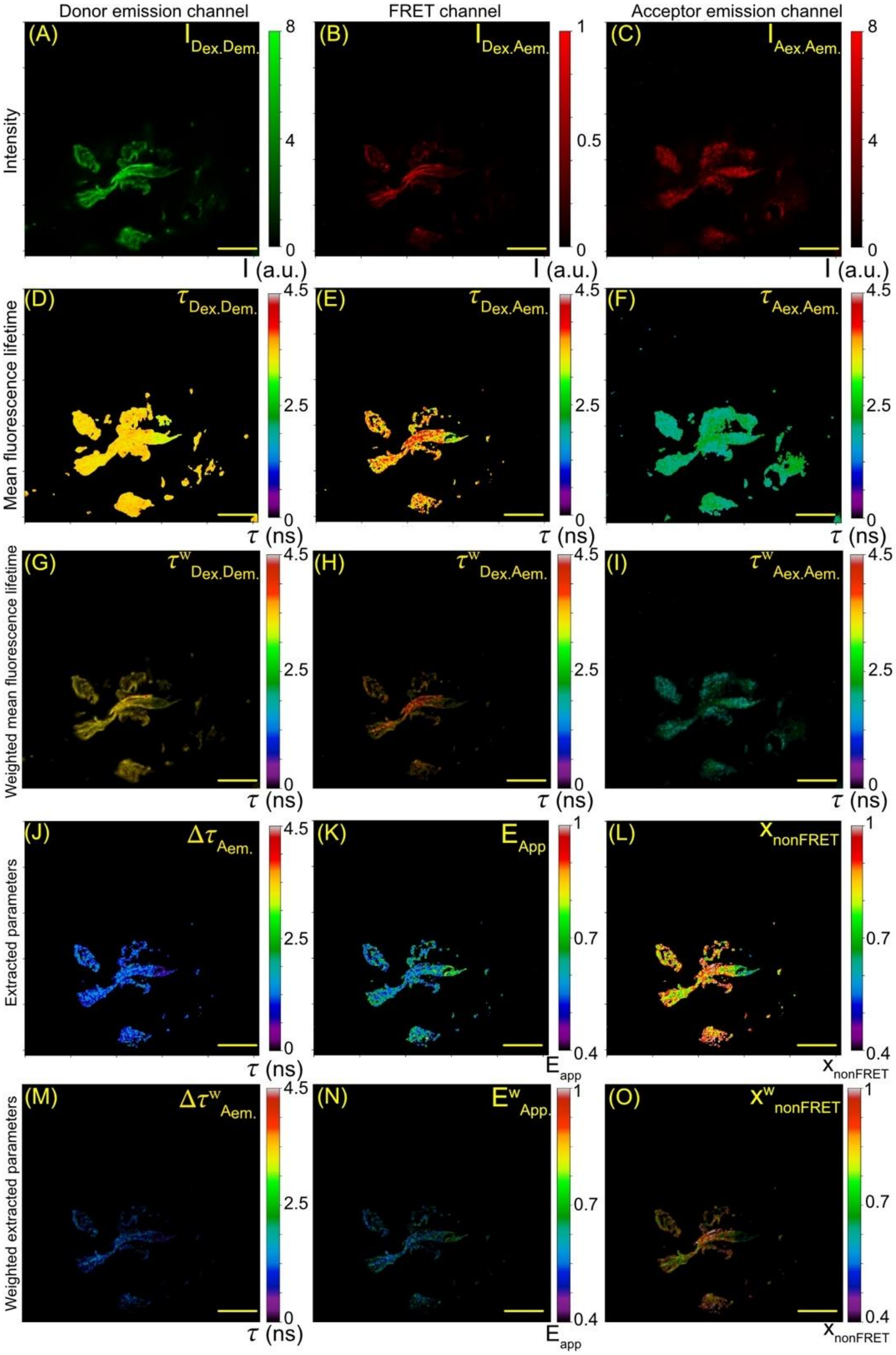


Figure S6. For cellular replicate #4, (A-C) Fluorescence intensity images of donor fluorescence following donor excitation (donor emission channel; A), Acceptor fluorescence following donor excitation and FRET-sensitization (FRET channel; B), and acceptor fluorescence following direct acceptor excitation (Acceptor emission channel; C), and the (D-F) corresponding mean photon nanotime images, and the (G-I) intensity-weighted mean photon nanotime images. (J-L) Images of the acceptor mean photon nanotime delay $\Delta\tau_{A_{em.}}$ (J), the apparent FRET efficiency $E_{App}$ (K), and the non-FRET molar fraction of donor-tagged molecules, $x_{nonFRET}$ (L), respectively, and (M-O) their respective intensity-weighted images. In the intensity-weighted images, hue encodes the underlying parameter, and brightness encodes the display weight. Scale bars 10 μm; 60x60 $μm^2$; 512x512 pixels; pixel dwell time 0.5 ms.

#### **Supplemental Figure S7**:

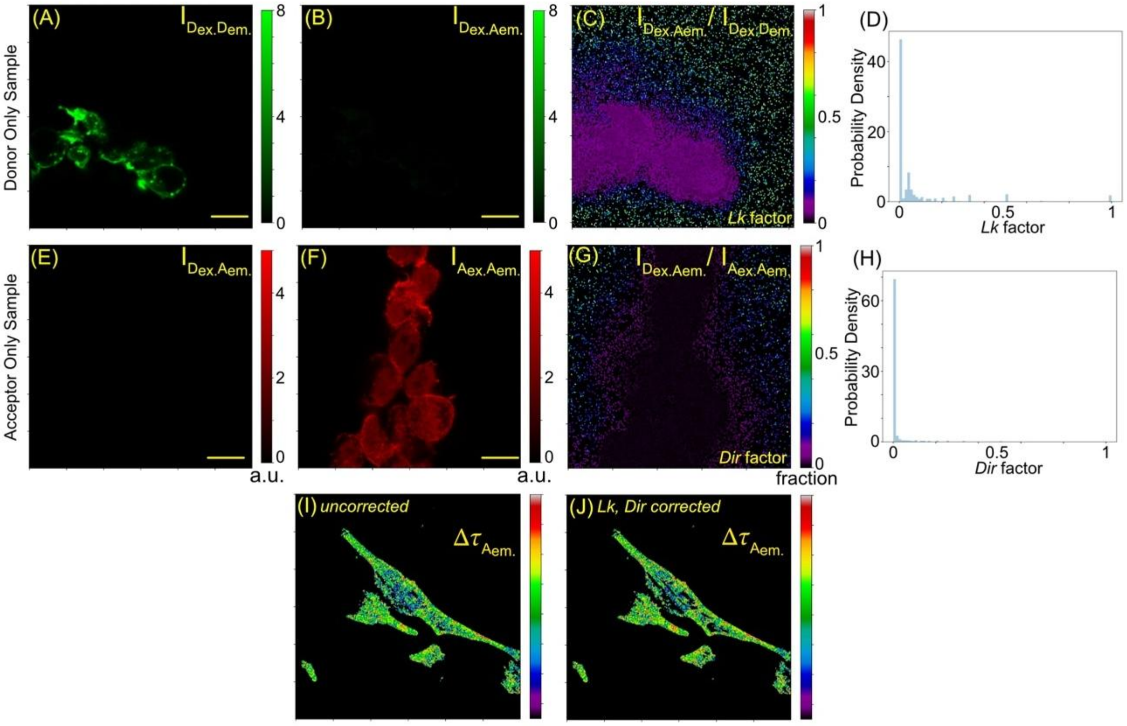


Figure S7. The minimal effect of crosstalk corrections in our measurements. Top panel (A-D): estimation of the coefficient of the donor fluorescence leakage into the acceptor fluorescence detection channel (*Lk*) using a donor-only sample. Middle panel (E-H): estimation of the coefficient of direct acceptor excitation with the excitation source intended for donor excitation (*Dir*) using an acceptor-only sample. Bottom panel (I-J): demonstrating the effect of *Lk* and *Dir* correction in the FRET-associated acceptor fluorescence lifetime delay images. Scale bars 10 μm; *60x60* $\mu m^2$*;* 512x512 pixels; pixel dwell time 0.5 ms.

### Supplemental Tables

**Table S1**. Selected FRET pairs and proposed excitation and fluorescence detection wavelengths for PIE-FLIM-FRET experiments, with the aim of minimizing *LK* and *Dir*.

| Donor | Acceptor | $R_0$ (Å)[1] | $\lambda_{Dex.}$ (nm)[2] | $\lambda_{Aex.}$ (nm)[3] | $\lambda_{Dem.}$ (nm)[4] | $\lambda_{Aem.}$ (nm)[5] |
|---|---|---|---|---|---|---|
| ATTO 488[6] | ATTO 643[6] | 50-51[8] | 488 | 640 | 525±17 | 690±35 |
| AF488 | AF647[6] | 56 | 488 | 640 | 525±17 | 690±35 |
| AF532[6] | AF647 | 61-62 | 488/520/532 | 640 | 585±35 | 710±20 |
| eGFP[7] | mCherry[7] | 51-54[9] | 450/455 | 532/568/590 | 525±17 | 680±50 |
| eGFP | mRaspberry[7] | 46-48 | 470 | 590 | 525±17 | 690±35 |
| eCFP[7] | mCherry | ~45[9] | 425 | 532/568/590 | 510±35 | 690±35 |

[1] The Förster distance, the distance at which the FRET efficiency is 50%. This sets the dynamic range of distances to be in the range of $½R_0$-$1½R_0$ ($E \approx 0.98–0.08$). Above $2R_0$, it can be considered as a non-FRET fraction. Below, $½R_0$, the FRET efficiency approaches 100%.

[2] Selected based on known wavelengths of picosecond pulsed-diode lasers, with a focus on maximizing *D* excitation and minimizing*D*ir.

[3] Selected based on known wavelengths of picosecond pulsed-diode lasers, with a focus on maximizing *A* excitation.

[4] Selected based on either existing bandpass filter, with other wavelengths rejected at an optical density of ≥5, or hypothesized bandpass filters, maximizing collection of *D* fluorescence photons.

[5] Selected based on either existing bandpass filter, with other wavelengths rejected at an optical density of ≥5, or hypothesized bandpass filters, maximizing collection of *A* fluorescence photons and minimizing *LK*.

[6] Organic dyes are selected either from ATTO or Alexa Fluor (AF) series of dyes, which are dyes that are in high use in fluorescence microscopy with optimal spectral properties. The selection strives to introduce dyes that are in high usage, as well as pairs of dyes that exhibit a good spectral separation. Organic dyes require cell-permeable labelling, such as HaloTag or SNAP-tag ligands.

[7] Most commonly used fluorescent proteins are selected (except for mRaspberry[1], which was selected to enhance the spectral separation from eGFP). The selection strives to introduce pairs that exhibit a good spectral separation.

[8] Calculated (theoretical) Förster distances.

[9] Akrap *et al.*[2]

#### References


1. Wang, L., Jackson, W.C., Steinbach, P.A., and Tsien, R.Y. (2004). Evolution of new nonantibody proteins via iterative somatic hypermutation. Proc. Natl. Acad. Sci. *101*, 16745–16749. https://doi.org/10.1073/pnas.0407752101.
2. Akrap, N., Seidel, T., and Barisas, B.G. (2010). Förster distances for fluorescence resonant energy transfer between mCherry and other visible fluorescent proteins. Anal. Biochem. *402*, 105–106. https://doi.org/10.1016/j.ab.2010.03.026.
